# Actomyosin extracts cleaved collagen IV to preserve basement membrane integrity during branching morphogenesis

**DOI:** 10.64898/2026.12.10.772448

**Authors:** E. Angelo Morales, Di Wu, Boaz Mohar, Jianping Zhu, Luke D. Lavis, Shaohe Wang

## Abstract

Growing organs must renew their enclosing basement membranes without rupturing them. Proteolysis and actomyosin contractility promote remodeling, but how they are coordinated to preserve integrity is unknown. Here, we generate *Col4a2-HaloTag* mice and show by pulse-chase labeling that collagen IV persists for weeks in adults but hours in embryonic salivary gland, lung, and kidney explants, turning over fastest at branching tips. In salivary glands, inhibiting metalloproteinases or myosin II slows turnover with divergent effects on integrity: with metalloproteinases inhibited, the basement membrane accumulates collagen IV but stays continuous; with myosin II inhibited, groups of epithelial cells breach it. Inhibiting metalloproteinases first prevents breaches. Metalloproteinase inhibition lowers the relative abundance of a putative cleavage product, and after myosin II inhibitor washout, glands where proteolysis was allowed lose more pre-existing collagen IV. These findings suggest that actomyosin removes proteolytically primed collagen IV, so that a growing basement membrane is renewed without failing.

## Introduction

During morphogenesis, epithelia expand, bend, and branch while remaining enclosed by basement membranes. These thin extracellular matrices provide signaling and polarity cues, but they also act as load-bearing tissue boundaries.^1,2^ The crosslinked collagen IV network is especially important for this mechanical function: collagen IV is dispensable for the initial deposition of basement membrane components in the mouse embryo, yet becomes essential for basement membrane integrity as mechanical demands increase.^3^ Developing tissues therefore face a general physical problem. Their basement membranes must be remodeled rapidly enough to accommodate changes in organ shape, but remain continuous enough to resist the forces that drive those changes. How cells renew a polymerized matrix without converting local remodeling into tissue-scale mechanical failure remains poorly understood.

In embryonic mouse salivary glands, hundreds of microperforations form in the basement membrane at expanding bud tips as the matrix moves rearward toward the ducts. Treatment with the broad-spectrum metalloproteinase inhibitor BB-94 or the myosin II inhibitor blebbistatin prevented microperforation formation and inhibited rearward matrix translocation.^4^ In the same organ, release of collagen IV NC1 domains by membrane-type 2 matrix metalloproteinase (MT2-MMP, also called MMP15) stimulates epithelial proliferation and expression of MT-MMPs and *Col4a2*, linking collagen IV proteolysis to its expression.^5^ Proteolytic scission weakens the matrix, whereas contractile force loads it; why their combination yields controlled, micron-scale remodeling rather than rupture is unknown.

Resolving this paradox requires tracking collagen IV turnover by following the loss of pre-existing molecules and the incorporation of new ones. Stable-isotope labeling measures collagen IV lifetimes in bulk tissue but cannot show where the matrix is renewed.^6,7^ Fluorescent-protein knock-ins of *Col4a1* and *Col4a2* now allow live imaging of endogenous collagen IV in mouse basement membranes and have revealed matrix deformation, movement, and local replenishment.^8,9^ Constitutive fluorescent proteins, however, do not distinguish pre-existing collagen from collagen made after a defined time, and photoconversion is limited to optically accessible, illuminated regions. A pulse-chase strategy that follows endogenous collagen IV across intact organs on timescales from hours to weeks has therefore been lacking.

HaloTag enables pulse labeling across intact organs by delivering a synthetic ligand at a defined time. These ligands bind HaloTag covalently and can be selected for their spectral properties and cell permeability.^10^ A saturating pulse of the first ligand marks the accessible pool at the start of the chase. A second ligand of a different color, applied later, labels protein that has since become accessible. Sequential HaloTag labeling has been used in vivo to measure endogenous synaptic protein turnover across the mouse brain and AMPA receptor exocytosis during defined behavioral windows.^11,12^ Whether the same approach could resolve turnover in a dense, crosslinked extracellular matrix remained an open question.

Here, we generated *Col4a2-HaloTag* knock-in mice by tagging endogenous COL4A2 at its C terminus. Homozygotes were viable and fertile. Using cell-impermeant ligands, we pulse-chased extracellular collagen IV. In embryonic salivary gland, lung, and kidney explants, collagen IV turnover occurred on the scale of hours and was fastest at branching tips. In salivary gland explants, metalloproteinase inhibition slowed turnover, and the basement membrane accumulated collagen IV while remaining continuous. Blocking myosin II also slowed the removal of pre-existing collagen IV, but in this case groups of epithelial cells breached the basement membrane. Inhibiting metalloproteinases first protected against these breaches, prompting us to ask whether proteolysis prepares collagen IV for subsequent removal. After washout of the myosin II inhibitor, we observed greater collagen IV removal in glands where proteolysis had been allowed beforehand. This result and the detection of a putative cleavage product support a model in which proteolysis primes collagen IV for actomyosin-dependent extraction. Together, these findings suggest that timely removal of proteolytically remodeled collagen IV helps preserve basement membrane integrity during growth.

## Results

### Col4a2-HaloTag knock-in mice enable pulse-chase measurement of endogenous collagen IV turnover

Collagen IV forms a load-bearing network in basement membranes, the thin extracellular matrix sheets that demarcate tissue boundaries^13^ (**Fig. 1A**). To track turnover of the widely distributed α1α1α2(IV) heterotrimer, we generated *Col4a2-HaloTag* knock-in mice by fusing HaloTag to the C terminus of endogenous COL4A2 (**Figs. 1A and S1A–C**). Homozygotes were viable, fertile, and overtly normal, with body weights comparable to those of wild-type mice (Fig. S1D,E). Immunoblotting of mouse embryonic fibroblast lysates showed a higher-molecular-weight COL4A2 band in homozygotes, consistent with the HaloTag fusion (**Fig. 1B**). In embryonic salivary gland, lung, and kidney, the HaloTag ligand signal overlapped with collagen IV immunostaining (**Figs. 1C and S2A**). In vivo JFX_673_-HTL labeling delineated basement membranes in adult tissues (**Fig. S2B,C**). Because loss of collagen IV compromises basement membrane integrity once mechanical demands rise,^3^ the viability and fertility of homozygotes, together with normal localization of the tagged protein, indicate that COL4A2-HaloTag assembles into a functional network.

**Figure 1.**
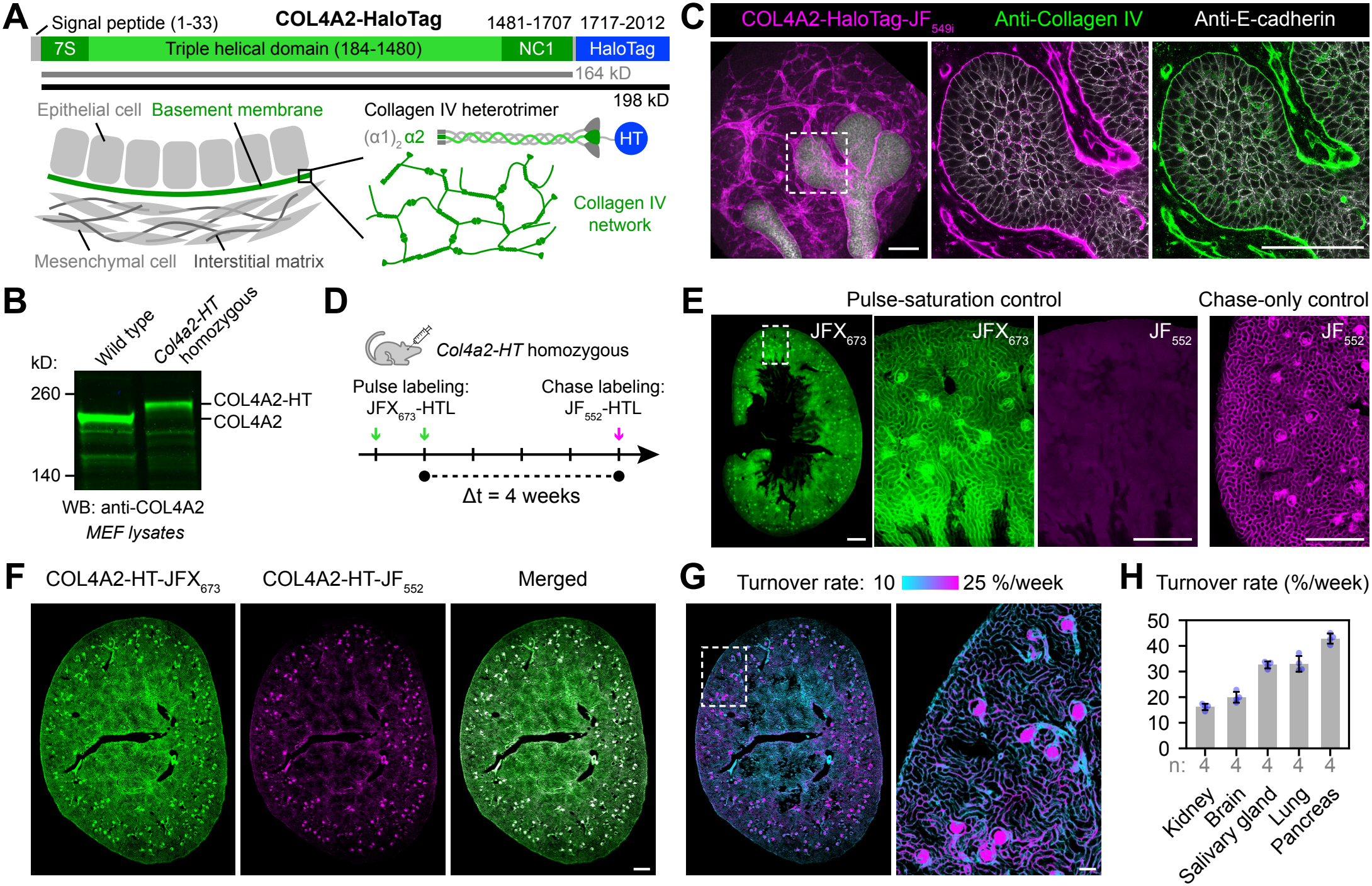
Col4a2-HaloTag knock-in mice enable pulse-chase measurement of endogenous collagen IV turnover. **(A)** Schematic of the C-terminal COL4A2-HaloTag fusion and assembly of α1α1α2(IV) heterotrimers into the basement membrane collagen IV network. **(B)** Anti-COL4A2 immunoblot of mouse embryonic fibroblast lysates from wild-type and homozygous *Col4a2-HT* mice. **(C)** Representative E13 salivary gland labeled with JF_549i_-HTL (magenta). The dashed box marks a bud. Higher-magnification views show HaloTag labeling (middle) and collagen IV immunostaining (green, right). E-cadherin immunostaining (white) marks the epithelium. **(D)** Adult pulse-chase labeling scheme. Mice received two retro-orbital injections of JFX_673_-HTL (green). After a four-week chase, JF_552_-HTL (magenta) labeled unoccupied HaloTag sites during paraformaldehyde perfusion. **(E)** Pulse saturation in adult kidney. JF_552_-HTL added at fixation labels HaloTag sites that the pulse left unoccupied. Pulse-saturation control: a mouse given two JFX_673_-HTL injections, then JF_552_-HTL at fixation; the boxed region is enlarged in both channels. Chase-only control: a mouse given JF_552_-HTL alone at fixation. The enlargements share one scale bar, and the two JF_552_ images were acquired and displayed with the same settings. (**F, G**) Representative adult kidney section after a four-week chase, showing pulse, chase, and merged images (F) and the corresponding map of apparent fractional collagen IV turnover (G). The boxed region in G is enlarged at right. (**H**) Apparent fractional collagen IV turnover in adult kidney, brain, salivary gland, lung, and pancreas. Turnover rates (%/week) were estimated from calibrated pulse and chase fluorescence at fixation. Each dot in H represents one mouse. Bars show means, with error bars indicating SD (n = 4 mice per organ). Scale bars, 100 μm in C and the enlargement in G, 1 mm in the whole-section views in E, and 500 μm in the enlargements in E and the merged image in F.

We therefore used *Col4a2-HaloTag* mice to measure collagen IV turnover in vivo, applying sequential HaloTag ligands to distinguish pre-existing from newly incorporated collagen IV in adult basement membranes. We delivered the bioavailable pulse ligand JFX_673_-HTL^14^ by retro-orbital injection and tested pulse saturation by perfusing mice with paraformaldehyde containing JF_552_-HTL,^15^ which labels unoccupied HaloTag sites during fixation^11^ (**Fig. 1D**). We used two injections. In the kidney, JF_552_-HTL applied at fixation then gave no detectable basement membrane signal, whereas it labeled basement membranes in a mouse that received JF_552_-HTL alone and was imaged with the same settings (**Fig. 1E**). The pulse also saturated lung basement membranes and labeled 93 to 96% of HaloTag sites in the brain, salivary gland, and pancreas, where turnover estimates were corrected for the unlabeled fraction.

We assessed turnover after a four-week chase, informed by stable-isotope estimates of COL4A2 half-lives on the scale of weeks to months in mouse brain.^6^ Pulse-labeled collagen IV remained detectable in the kidney at four weeks, and several glomeruli showed higher chase-to-pulse ratios than the surrounding cortex in the representative section (**Fig. 1F**). Turnover varied spatially within the kidney and the other four organs (**Figs. 1G and S3A–D**). Mean turnover was highest in the pancreas, intermediate in the lung and salivary gland, and lower in the brain and kidney (**Fig. 1H**). Half-lives calculated from the mean organ rates ranged from about 1.6 to 4.3 weeks. These measurements show that new collagen IV is incorporated alongside matrix that persists for weeks.

### Collagen IV turnover is rapid and varies by region and developmental stage in embryonic explants

We next asked how quickly collagen IV turns over in different regions of the developing salivary gland. To estimate turnover rates at bud tips and ducts, we saturated accessible HaloTag sites in embryonic salivary gland explants with AF488-HTL, then imaged the explants live during a chase in medium containing fluorogenic JF_585_-HTL^16^ (**Video S1**). Based on these estimates, we chose chase intervals of 1.5 h for bud tips and 12 h for ducts so that both labels could be measured reliably in each region.

For the endpoint measurements, we used two cell-impermeant ligands to label the extracellular collagen IV pool. We pulse-labeled pre-existing collagen IV with AF488-HTL and chase-labeled newly incorporated collagen IV with JF_549i_-HTL^12^ (**Fig. 2A**). We fixed separate batches at each endpoint and used single-color controls to correct for bleedthrough and calibrate pulse and chase fluorescence (**Fig. S4A,D**). To assess pulse saturation, we varied the pulse duration and used a second ligand during fixation to detect unoccupied HaloTag sites. Pulses of 30 min or longer saturated accessible sites in control glands (**Fig. S4B,C**), and pulses of 1 h or longer did so in BB-94-treated glands, in which collagen IV had accumulated (**Fig. S4E,F**).

**Figure 2.**
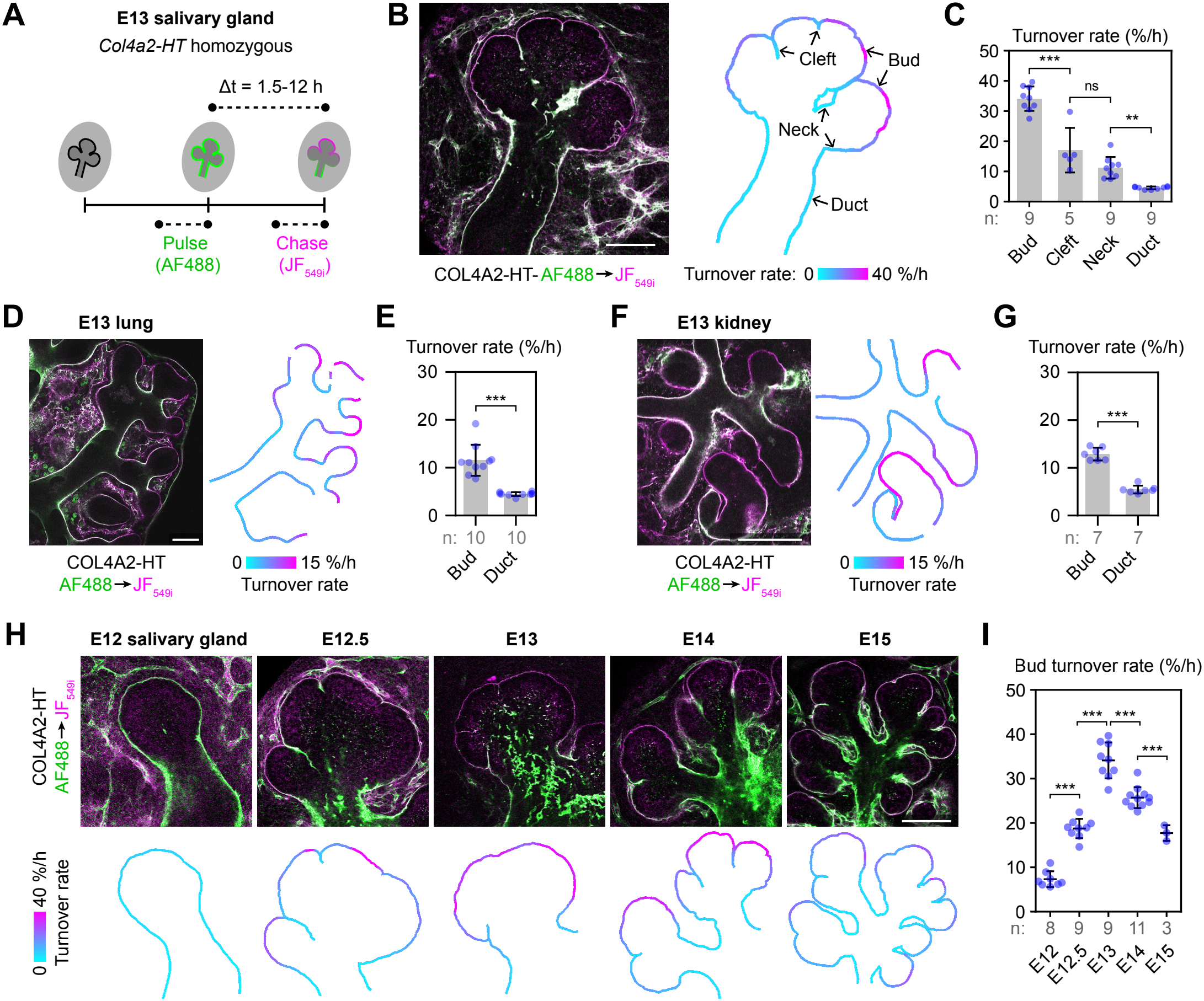
Collagen IV turnover is rapid and varies by region and developmental stage in embryonic explants. **(A)** Endpoint pulse-chase labeling scheme for E13 salivary gland explants from homozygous *Col4a2-HT* embryos. AF488-HTL (green) labels pre-existing extracellular collagen IV, and JF_549i_-HTL (magenta) labels newly incorporated collagen IV near the end of the chase. Explants were fixed after a 1.5 h chase for bud-tip measurements or a 12 h chase for duct measurements. **(B)** Representative salivary gland pulse-chase image (left) and corresponding map of apparent fractional collagen IV turnover along the epithelial basement membrane (right). Arrows identify bud tips, clefts, bud necks, and ducts. **(C)** Apparent fractional turnover rates at bud tips, clefts, bud necks, and ducts in salivary gland explants. (**D, F**) Representative pulse-chase images (left) and corresponding turnover maps (right) for E13 lung (D) and kidney (F) explants. (**E, G**) Apparent fractional turnover rates at bud tips and ducts in E13 lung (E) and kidney (G) explants. **(H)** Representative pulse-chase images (top) and corresponding turnover maps (bottom) of salivary gland explants at E12, E12.5, E13, E14, and E15. **(I)** Apparent fractional turnover rates at salivary gland bud tips across these stages. Turnover rates (%/h) were estimated from calibrated pulse and chase fluorescence at fixation. Each dot represents one explant. Bars in C, E, and G and horizontal lines in I show means, with error bars indicating SD. Sample sizes are shown below each group. Tukey’s HSD was used to compare regions (C), bud tips and ducts within each organ (E and G), and developmental stages (I). Two and three asterisks indicate adjusted *p* < 0.01 and < 0.001, respectively. ns or n.s., not significant. Scale bars, 100 μm.

In salivary gland explants, the chase signal was prominent at growing bud tips, and the pulse signal persisted along ducts (**Fig. 2B**). The apparent fractional turnover rate at bud tips was about 7.5 times the rate along ducts (34%/h versus 4.5%/h), with intermediate rates at clefts (17%/h) and bud necks (11%/h) (**Fig. 2C**). Turnover was also faster at bud tips than along ducts in E13 lung and kidney explants, extending this spatial pattern to two other branching organs (**Fig. 2D–G**).

To determine when bud-tip turnover was fastest, we compared salivary gland explants from embryonic day 12 (E12) through E15. The rate rose from about 7%/h at E12 to a peak of 34%/h at E13, then declined to 18%/h by E15 (**Fig. 2H–I**). This early peak prompted us to ask how growing bud tips maintain basement membrane integrity during rapid collagen IV renewal.

### Metalloproteinase and myosin II inhibition slow collagen IV turnover with divergent effects on basement membrane integrity

To test how metalloproteinases and myosin II contribute to rapid collagen IV renewal at growing bud tips, we pulse-chase labeled E13 salivary gland explants that had been treated for about 24 h with the broad-spectrum metalloproteinase inhibitor BB-94, the myosin II inhibitor blebbistatin, or both (**Fig. 3A**). Inhibiting either activity slowed turnover: the apparent rate fell from about 31%/h in vehicle controls to 13%/h with myosin II inhibition and 9%/h with metalloproteinase inhibition. Inhibiting both gave the lowest rate, about 5%/h (**Fig. 3B**).

**Figure 3.**
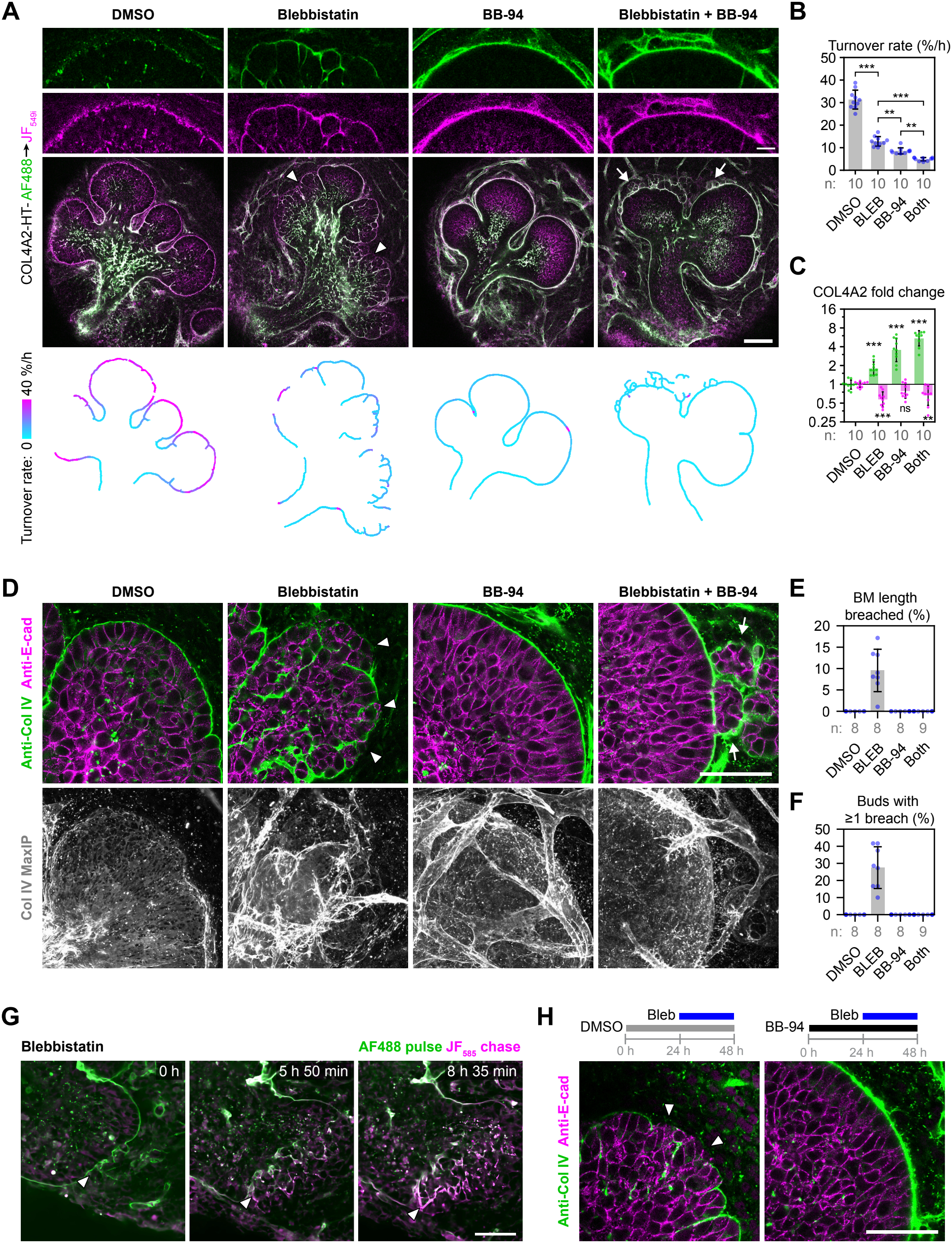
Metalloproteinase and myosin II inhibition slow collagen IV turnover with divergent effects on basement membrane integrity. **(A)** Representative E13 salivary gland explants treated with DMSO, blebbistatin (BLEB), BB-94, or both inhibitors (Both). Separate bud-tip views of the AF488-HTL pulse (green) and JF_549i_-HTL chase (magenta) appear above merged gland images and maps of apparent fractional collagen IV turnover along the epithelial basement membrane. **(B)** Apparent fractional collagen IV turnover rates (%/h) at bud tips after a 2 h chase. **(C)** Fold changes in retained pulse fluorescence (green) and endpoint chase fluorescence (magenta) at bud tips. Each signal was normalized to its corresponding DMSO mean within the same experimental batch. **(D)** Representative bud tips from the indicated treatments. Optical sections show collagen IV (green) and E-cadherin (magenta) immunostaining above collagen IV maximum-intensity projections. **(E)** For each gland, the summed breach length across scored buds is expressed as a percentage of the total basement membrane length scored in those buds. Breaches were scored as gaps of at least 10 μm in collagen IV labeling. **(F)** Percentage of scored buds with at least one basement membrane breach in each gland. **(G)** Selected frames from Video S2 showing epithelial cells protruding through the basement membrane at a blebbistatin-treated bud tip. The AF488-HTL pulse is shown in green and the JF_585_-HTL chase in magenta. **(H)** Representative bud tips immunostained for collagen IV (green) and E-cadherin (magenta). Explants received DMSO (left) or BB-94 (right) from 0 to 48 h. Blebbistatin was added to both groups at 24 h. Four glands were examined per condition. Arrowheads mark basement membrane breaches in A, D, and H and the breach site over time in G. Arrows in A and D mark epithelial blisters in explants treated with both inhibitors. The blister in D connects to the bud through a narrow passage. Each dot in B, C, E, and F represents one gland. Bars show means ± SD (log_2_ scale in C). Sample sizes are shown below each group. Tukey’s HSD compared treatments in B and each inhibitor treatment with DMSO in C, with separate tests for pulse and chase log_2_ fold changes. One, two, and three asterisks indicate adjusted *p* < 0.05, < 0.01, and < 0.001, respectively. ns, not significant. Scale bars, 20 μm in the bud-tip views in A, 100 μm in the merged gland images in A, and 50 μm in D, G, and H.

We then compared the amounts of pre-existing (pulse-labeled) and newly incorporated (chase-labeled) collagen IV at bud tips at the end of the chase. Relative to vehicle controls, myosin II inhibition raised pre-existing collagen IV about 1.8-fold and lowered newly incorporated collagen IV by about 40%. Metalloproteinase inhibition raised pre-existing collagen IV about 3.6-fold alone and about 5.5-fold in combination with myosin II inhibition, consistent with accumulation during the 24 h of treatment. Newly incorporated collagen IV did not change significantly with metalloproteinase inhibition alone but fell by about a third with both inhibitors (**Fig. 3C**). Both treatments therefore left more pre-existing collagen IV at bud tips, and myosin II inhibition also reduced incorporation of new collagen IV.

With metalloproteinases inhibited, the basement membrane accumulated collagen IV, appeared thicker, and remained continuous. Myosin II inhibition also slowed turnover, yet the glands developed multicellular breaches at bud tips, defined as gaps of at least 10 μm in the basement membrane along the bud in single optical sections (**Fig. 3D–F**). Breaches arose in about a quarter of buds, while neighboring buds kept a continuous basement membrane (**Fig. 3A,F**). To follow how a breach developed, we imaged blebbistatin-treated buds over time by two-photon excitation at 920 nm or longer, which avoids photoinactivation of blebbistatin by blue light. At a site where the basement membrane initially appeared continuous, a group of epithelial cells subsequently protruded through it and extended beyond the original bud contour (**Fig. 3G** and **Video S2**). Disrupted basement membrane labeling was also apparent in a blebbistatin-treated E12 lung explant (**Fig. S5A**).

Breaches arose when myosin II was inhibited while proteolysis continued. We therefore asked whether blocking proteolysis would preserve basement membrane integrity during myosin II inhibition. We began BB-94 pretreatment the day before adding blebbistatin, based on a time course in which most of the increase in collagen IV intensity at bud tips occurred within the first 24 h (**Fig. S5B**). Glands pretreated with BB-94 for a day before blebbistatin was added were protected from breaches and blisters (**Fig. 3H**). When both inhibitors were added together, breaches were also absent (**Fig. 3E,F**), but epithelial blisters, clusters of epithelial cells outside the main bud, most of them connected to it through a narrow passage in the basement membrane, still formed (**Fig. 3A,D**). One possibility was that proteolysis prepares collagen IV for removal, leaving the matrix vulnerable if myosin II is inhibited before that material can be cleared. This led us to ask whether proteolysis can prime collagen IV for removal while myosin II is inhibited.

### Proteolysis primes collagen IV for subsequent actomyosin-dependent removal

We first asked whether metalloproteinases generate a collagen IV cleavage product in the matrix. Because HaloTag ligands bind covalently, in-gel fluorescence detects full-length COL4A2-HaloTag and any product that retains its tagged C terminus. We cultured salivary gland explants with vehicle, blebbistatin, BB-94, or both inhibitors for approximately 24 h, labeled extracellular COL4A2-HaloTag in intact glands with cell-impermeant AF488-HTL, and resolved the lysates next to a fibroblast lysate that provided a full-length reference (**Fig. 4A,B**).

**Figure 4.**
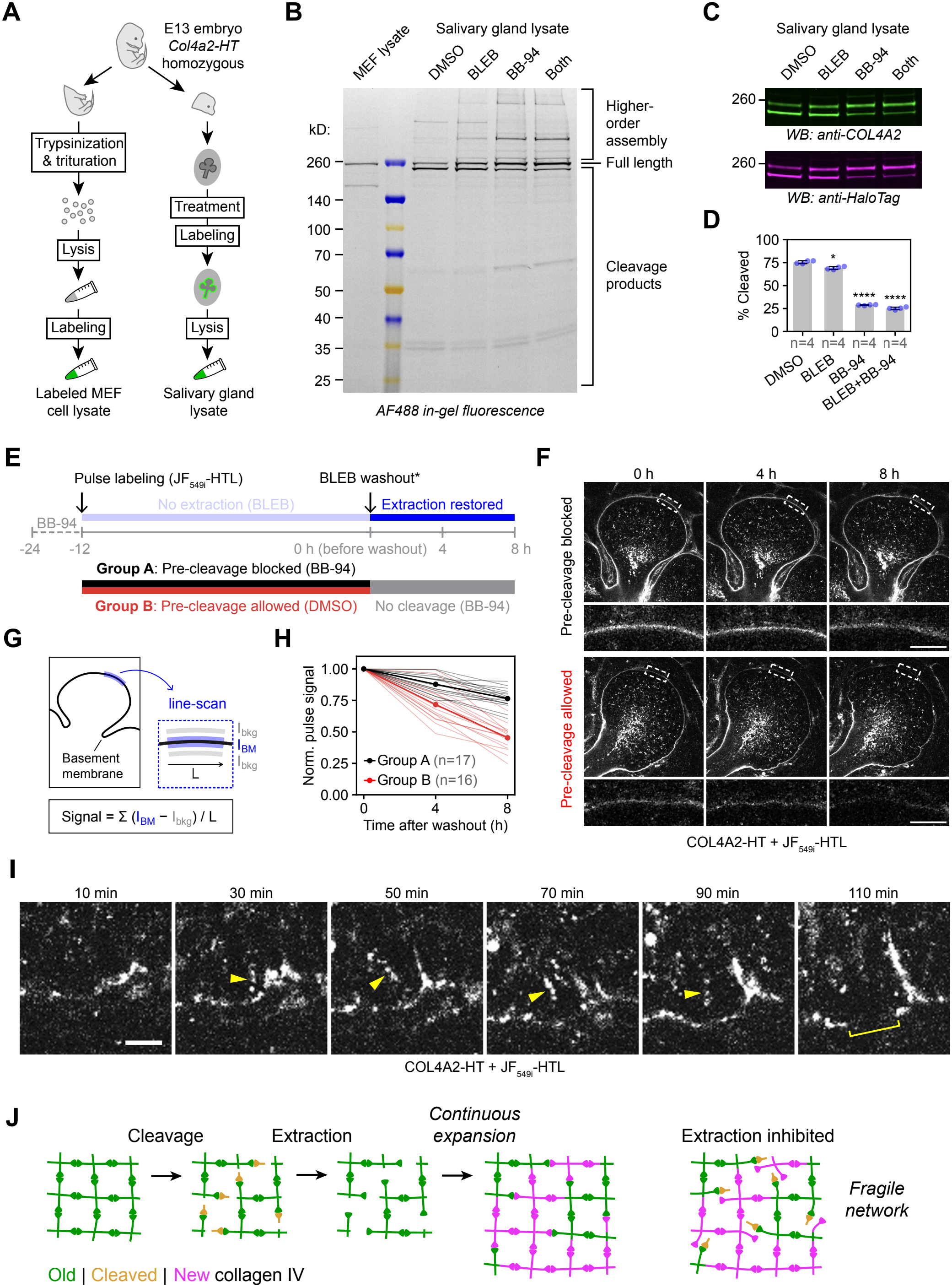
Proteolysis primes collagen IV for subsequent actomyosin-dependent removal. (**A**) Sample preparation from homozygous *Col4a2-HT* E13 mouse embryos. Freshly isolated fibroblasts were lysed before AF488-HTL labeling. Intact salivary gland explants were labeled with cell-impermeant AF488-HTL after approximately 24 h of treatment, then lysed. (**B, C**) In-gel AF488 fluorescence (B) and anti-COL4A2 and anti-HaloTag immunoblots (C) of gland lysates after treatment with DMSO, blebbistatin (BLEB), BB-94, or both inhibitors. In B, each salivary gland lane contains pooled lysate from two glands, and the predominant fibroblast band is the full-length COL4A2-HaloTag reference. **(D)** Background-corrected AF488 fluorescence of the major putative cleavage band just below the full-length band, as a percentage of the combined signal from both bands. Bars show means ± SD. Each dot represents one lane containing pooled lysate from two glands, with four lanes per group across independent experiments. Two-sided paired t-tests compared each treatment with matched DMSO, with Holm adjustment across three comparisons. One and four asterisks indicate adjusted *p* ≤ 0.05 and ≤ 0.0001, respectively. **(E)** Sequential washout scheme. Explants received 12 h of BB-94 with a JF_549i_-HTL pulse near the end, then 12 h of blebbistatin with BB-94 (group A, prior cleavage blocked) or DMSO (group B, prior cleavage allowed). The asterisk marks the shared 1 h incubation with BB-94 and blebbistatin before washout. Both groups then received BB-94 alone for 8 h. **(F)** Pulse-labeled collagen IV in representative salivary gland buds before washout (0 h) and at 4 and 8 h afterward. Boxed regions are enlarged below. Scale bars, 20 μm. **(G)** Line-scan measurement of pulse fluorescence per unit basement membrane length. **(H)** Pulse fluorescence normalized to the 0 h value for each gland. Thin lines show individual glands and thick lines show group means (17 glands in A and 16 in B across three repeats). **(I)** Selected frames from Video S3 of a DMSO control explant. Two control glands were imaged, one in each of two independent sessions. Arrowheads mark labeled collagen IV puncta beside a brighter strand that extends from the basement membrane, and the bracket marks the gap that later appears in labeled collagen IV beneath them. Times are from the start of imaging. Scale bar, 10 μm. **(J)** Working model. Proteolytic cleavage primes collagen IV for actomyosin-dependent clearance. New collagen IV is incorporated as the basement membrane expands. When clearance is inhibited, retained cleaved collagen IV may weaken the network.

Control glands showed two major bands, one migrating with the full-length reference and one just below it, along with fainter species at higher and lower molecular weights (**Figs. 4B and S6A**). Anti-COL4A2 and anti-HaloTag immunoblots detected both major bands and fainter species at corresponding positions (**Figs. 4C and S6B,C**). The small shift in apparent molecular weight and retention of the C-terminal tag are consistent with loss of a short N-terminal segment. BB-94 reduced the lower band as a fraction of the two major bands, alone and in combination with blebbistatin (**Fig. 4D**), suggesting that BB-94-sensitive metalloproteinases contribute to generating this putative cleavage product.

BB-94-sensitive cleavage continued during myosin II inhibition: with blebbistatin alone, the lower band still made up most of the two major bands, far more than with both inhibitors and slightly less than in controls (**Fig. 4D**). The fraction did not rise above the control level. However, bud tips, where removal is fastest, likely hold only a small share of the gland’s collagen IV, so a rise confined to them may go undetected in whole-gland lysates.

We next asked whether proteolysis during myosin II inhibition increases the collagen IV removed once myosin II activity returns. We pulse-labeled extracellular collagen IV in BB-94-treated glands, then held contralateral glands in blebbistatin for 12 h either with BB-94, to block cleavage, or without it, to allow cleavage. After returning both groups to BB-94 and acquiring a baseline image, we washed out blebbistatin and followed the pulse label for 8 h in BB-94 alone, so that both groups were measured under the same conditions (**Fig. 4E**).

The image series showed greater loss of basement membrane pulse signal when prior cleavage had been allowed (**Fig. 4F**). Line scans (**Fig. 4G**) showed mean retention at 8 h of approximately 45% of baseline when prior cleavage was allowed (16 glands) and 76% when it was blocked (17 glands), across three experimental repeats (**Fig. 4H**).

To visualize collagen IV removal, we labeled extracellular COL4A2-HaloTag with cell-impermeant JF549i-HTL before live two-photon imaging. In the control explant, labeled collagen IV puncta moved along the outer epithelium, and we captured an episode in which labeled material left the basement membrane and a gap in labeled collagen IV appeared at that site (**Fig. 4I and Video S3**). The blebbistatin-treated explant had few such puncta (**Video S3**). Because the cell-impermeant ligand was applied before imaging, the puncta likely derive from collagen IV that was extracellular at labeling.

Together, these findings support a working model in which metalloproteinase-dependent cleavage primes basement membrane collagen IV for subsequent actomyosin-dependent cellular extraction (**Fig. 4J**).

## Discussion

Using *Col4a2-HaloTag* mice, we found that endogenous collagen IV persisted for weeks in adult tissues and turned over on the scale of hours at growing branch tips in embryonic explants. In salivary glands, inhibition of either metalloproteinases or myosin II slowed turnover. The basement membrane remained continuous during metalloproteinase inhibition and developed multicellular breaches during myosin II inhibition. Together, the washout and pretreatment experiments suggest that coupling proteolytic priming to myosin II-dependent removal allows a growing epithelium to renew the load-bearing matrix that keeps it enclosed.

During normal bud expansion, the basement membrane develops microscopic perforations and moves rearward while continuing to enclose the epithelium. Harunaga et al.^4^ showed that these behaviors require metalloproteinase activity and myosin II and proposed that proteolysis makes the matrix more distensible so that cells can pull and reshape it. Microperforations are smaller than a cell and close within hours of myosin II inhibition.^4^ The breaches described here span several cell widths and arose in a minority of buds, next to buds whose basement membrane remained continuous. Our washout and in-gel fluorescence results suggest that proteolysis also prepares collagen IV for subsequent removal (**Fig. 4D,H**).

Myosin II inhibition allowed groups of epithelial cells to protrude through the basement membrane. Pretreatment with a metalloproteinase inhibitor protected against these breaches (**Fig. 3H**). Adding both inhibitors together still permitted blisters in visibly thickened basement membrane (**Fig. 3A,D**). Most blisters stayed connected to the bud through a narrow passage, consistent with cells herniating through small openings that did not widen into breaches while metalloproteinases were inhibited. This dependence on treatment history suggests that the growing boundary becomes vulnerable when proteolytic remodeling has begun and removal is impaired. Covalent cross-links in collagen IV networks include lysyl oxidase-dependent links at N-terminal 7S junctions and peroxidasin-generated sulfilimine bonds at C-terminal NC1 junctions.^17–19^ Cleavage could disrupt load-bearing connections while leaving parts of a collagen molecule attached. In a covalently linked network, scattered cleavage would be expected to free small network fragments rather than single molecules, so the material that cells remove need not be enriched for cleaved chains. During BB-94 pretreatment, myosin II can still act as new proteolytic priming is reduced. This interval may allow previously primed collagen IV to clear before myosin II is inhibited. Changes to the matrix during pretreatment and effects of myosin II inhibition on epithelial force transmission could also affect susceptibility to breaches.

In salivary gland, lung, and kidney explants, collagen IV turned over faster at branch tips than along ducts. At salivary gland tips, turnover rose sharply from E12 to E13 and declined by E15, showing that the rate of renewal changes within the same anatomical compartment as branching proceeds. What sets the local rate is unknown, but other systems point to cytoskeletal tension, matrix composition, and spatially patterned protease expression. Earlier lung studies linked branch-tip basement membrane thinning to Rho-dependent tension in mice and to mesenchymal MMP2 in chickens.^20,21^ In *Drosophila* wing discs, measurements with an endogenous fluorescent timer showed that perlecan changes collagen IV lifetime, and modeling linked that lifetime to matrix stress relaxation.^22^ In the early mouse embryo, Nodal signaling regulates MMP2 and MMP14 expression and helps localize basement membrane perforations to the future primitive streak region.^23^

The hour-scale rates in explants are likely conservative, because explants branch more slowly than the intact embryo, and they are not unique to culture: collagen IV turns over on the scale of hours in intact Drosophila embryos.^24^ We did not measure embryonic turnover in vivo because free HaloTag ligand clears from mouse tissue with a time constant on the order of an hour,^11^ too slowly to define a pulse at these rates. In adult kidney, our half-life estimate of about 4 weeks is in line with stable-isotope measurements, which gave median collagen IV half-lives of about 3 weeks at 8 weeks of age and 8 weeks at 22 weeks of age.^7^ In lung, heavy-water labeling found about 20% of collagen IV in the insoluble matrix newly synthesized after 3 weeks,^25^ which corresponds to a half-life of about 9 weeks, longer than our estimate of about 2 weeks for the ligand-accessible pool.

With the *Col4a2-HaloTag* knock-in, a timed ligand pulse labels pre-existing collagen IV across multiple organs in living mice. In explants, sequential labeling with cell-impermeant ligands distinguishes pre-existing from newly incorporated extracellular collagen IV in the same basement membrane. The covalent label survives gel electrophoresis, allowing us to resolve molecular forms of extracellularly labeled COL4A2 that retain the tagged C terminus. These assays complement existing approaches. Stable-isotope labeling measures collagen IV lifetimes without a tag but averages over homogenized tissue.^6,7,25^ Fluorescent-protein reporters support live imaging,^9^ and photobleaching or photoconversion measures exchange within the illuminated region.^8^ Cre-dependent tag switching distinguishes collagen IV made before and after recombination across a tissue, on timescales set by recombination and expression of the new tag.^26^ With HaloTag, ligand delivery sets the pulse, so one allele reports turnover over hours in explants and over weeks in adult organs, with spatial resolution across intact tissue.

HaloTag pulse-chase could show how collagen IV renewal changes during other morphogenetic events and under different physiological demands in adults. In models of metastasis, imaging both labels at invasion sites could reveal whether local loss of pre-existing collagen IV or altered incorporation of new collagen IV precedes basement membrane breaching. Across these settings, how does matrix renewal influence whether a load-bearing tissue boundary stays intact or is breached? In a developing organ, timely removal after cleavage could limit how much of the network remains partially remodeled at any one time. The surrounding matrix could then continue to bear load as collagen IV is replaced locally. Coordinating renewal at this scale would allow a growing tissue to change shape while continually rebuilding the boundary that contains it.

## Acknowledgements

We thank the Vivarium, Gene Targeting & Transgenics, Anatomy and Histology, and Project Technical Resources (PTR) teams and the Open Chemistry initiative at Janelia Research Campus for their support. We especially thank C. Christoforou and K. Close for assistance with salivary gland dissections. We thank C. de Caestecker for critical comments on the manuscript. This work was supported by the Howard Hughes Medical Institute. We used large language model tools, including OpenAI’s ChatGPT and Codex and Anthropic’s Claude, to assist with language editing and data analysis. The authors take responsibility for the analyses and the final manuscript.

## Author contributions

E.A.M. and S.W. conceived the study and designed the experiments. E.A.M. performed most of the experiments and all of the data analysis. D.W. contributed to the design and characterization of the knock-in allele and to early experiments. B.M. performed in vivo labeling and brain imaging. J.Z. and L.D.L. provided HaloTag ligands. E.A.M. and S.W. wrote the manuscript with input from all authors.

## Competing interests

Authors declare no competing interests.

## Data and code availability

Source data for the plotted figure panels and the code that regenerates the plots are available at https://github.com/shaohewanglab/Morales2026. Raw data will be deposited in the Janelia Figshare repository upon publication.

## Materials availability

*Col4a2-HaloTag* mice will be available from The Jackson Laboratory after publication. Until then, they are available from the corresponding author upon request.

## Methods

### Mice

All animal procedures were approved by the Institutional Animal Care and Use Committee of the Janelia Research Campus, Howard Hughes Medical Institute (25-0279). *Col4a2-HaloTag* mice were generated and maintained on the FVB/NJ background, and homozygous animals were used unless noted. Wild-type FVB/NJ mice served as controls. For timed matings, noon of the day a vaginal plug was detected was designated embryonic day (E) 0.5. Embryo sex was not determined, and all embryos were used.

### Generation of the *Col4a2-HaloTag* knock-in allele

The *Col4a2-HaloTag* knock-in allele was generated by microinjection of Cas9-mSA mRNA (75 ng/μL), sgRNA (50 ng/μL), and biotin-PCR donors (20 ng/μL) into the cytoplasm of 2-cell embryos.^27^ The Cas9-mSA mRNA was synthesized using PCS2+Cas9-mSA (Addgene, 103882) and mMESSAGE mMACHINE SP6 Transcription Kit (Thermo Fisher Scientific, AM1340) following the manufacturer’s instructions. The biotin-PCR donors were PCR amplified from a plasmid with homology arms flanking the insert (synthesized by Twist) using biotinylated primers (IDT). The sgRNA was synthesized using the MEGAshortscript T7 Transcription Kit (Thermo Fisher Scientific, AM1354) and cleaned up using the MEGAclear Transcription Clean-Up Kit (Thermo Fisher Scientific, AM1908) following the manufacturer’s instructions. The sgRNA template was PCR amplified using the following primers: 5′-CCTTAATACG ACTCACTATA GG [sgRNA sequence] gttttagagc taGAAAtagc-3′ and 5′-AAAAGCACCG ACTCGGTGCC ACTTTTTCAA GTTGATAACG GACTAGCCTT ATTTTAACTT GCTATTTCTA GCTCTAAAAC-3′. The sgRNA sequence was 5′-GTGTGCATGAAGAATCTGTG-3′.

### Genotyping

PCR genotyping used two forward primers, P1 (5′-CCAGGGTCTATGTGACAGAT-3′) and P2 (5′-TTCCCAAACGAGCTGCCAAT-3′), and a common reverse primer, P3 (5′-CTTTGGGATCAGCATCTGAG-3′). The diagnostic amplicons were 992 bp for the wild-type allele (P1/P3) and 539 bp for the knock-in allele (P2/P3).

### Embryonic salivary gland isolation and culture

Submandibular salivary glands were dissected from E12-E15 *Col4a2-HaloTag* embryos as previously described.^28^ Briefly, embryos were decapitated with a scalpel (Fine Science Tools, 10011-00 and 10003-12). The detached head was held laterally by inserting one prong of a pair of forceps (Fine Science Tools, 11251-20) through the dorsal surface, and the scalpel was used to cut across the oral opening, separating the mandible and tongue region, where the submandibular glands are located. Under a dissecting microscope, the mandible was placed on a glass surface with the tongue facing down and bisected along the midline with forceps to expose the tongue and the paired submandibular glands attached at its base. Surrounding tissue was removed, and the glands were detached with forceps and transferred to a 35 mm dish containing 2 mL of organ culture medium, consisting of DMEM/F-12 (Thermo Fisher Scientific, 11039047) supplemented with 1× penicillin-streptomycin (100 units/mL penicillin and 100 μg/mL streptomycin; Thermo Fisher Scientific, 15140163), 2 mM L-glutamine (Thermo Fisher Scientific, 25030081), 150 μg/mL vitamin C (MilliporeSigma, A7506), and 50 μg/mL transferrin (MilliporeSigma, T8158).

Each gland was cultured on a 13 mm polycarbonate filter (0.2 μm pores) floating on medium in 6-well plates at 37 °C in a humidified atmosphere with 5% CO_2_.

For live imaging, explants were mounted between the cover glass and a polycarbonate filter so that they stayed in contact with medium during imaging. For experiments with a single condition per dish, a silicone imaging spacer (6.35 mm diameter × 120 μm; Grace Bio-Labs, 470352) was attached to the cover glass of a 50 mm glass-bottom dish (MatTek, P50G-1.5-14-F), and 4 μL of medium was placed at its center. Explants were transferred into this drop and covered with a new polycarbonate filter, and 2 mL of medium was added to the dish.

To image two or more treatments in the same dish, explants for each treatment were mounted in the same way in separate wells of a silicone insert (ibidi, 80469) attached to the cover glass, in 8.5 μL drops of medium. Each well held up to 200 μL of its own medium, and ligand washes and medium changes were done within each well.

Mounted explants were returned to the incubator for at least 2 h to recover before imaging.

### Embryonic lung and kidney isolation and culture

Lungs and kidneys were isolated from E12 or E13 *Col4a2-HaloTag* embryos. After embryos were decapitated for salivary gland isolation, the body was opened under a dissecting microscope to expose the thoracic and abdominal organs, and the lungs and kidneys were freed with fine forceps (Fine Science Tools, 11251-20). The thoracic organs were pulled out of the embryo by grasping the heart, and the lungs were separated from the surrounding organs. For the kidneys, the liver and surrounding tissue were removed, and the gut was followed caudally to find the paired, bean-shaped kidneys near the lower back of the embryo. Organs were collected in a 35 mm dish containing DMEM/F-12. To improve HaloTag ligand labeling during pulse-chase experiments, lungs were separated into smaller lobes similar in size to a salivary gland, whereas kidneys were used intact. Lung and kidney explants were cultured under the same conditions as salivary glands.

### Isolation and culture of mouse embryonic fibroblasts

Mouse embryonic fibroblasts (MEFs) were isolated following a published protocol.^29^ Briefly, *Col4a2-HaloTag* embryos were collected at E13 to E14 and transferred to fresh PBS, and the internal organs were removed. The remaining tissue was placed in 0.25% trypsin-EDTA, minced into 1 to 2 mm fragments, and incubated at 37 °C for 10 min. Dissociated cells were resuspended in MEF culture medium, consisting of DMEM (Thermo Fisher Scientific, 10566024) supplemented with 10% fetal bovine serum (FBS; Cytiva, SH30071.03) and 1× penicillin-streptomycin, plated at three embryos per T75 flask, and cultured at 37 °C. Non-adherent cells and debris were removed the next day. Wild-type MEFs were isolated in the same way from CD-1 embryos. MEFs were passaged at confluency by rinsing with HBSS (Thermo Fisher Scientific, 14170161) and detaching with 0.05% trypsin-EDTA (Thermo Fisher Scientific, 25300120). Cells were cryopreserved in MEF culture medium containing 10% DMSO.

### HaloTag ligands

Five HaloTag ligands (HTLs) were used. The cell-impermeant ligands Alexa Fluor 488-HTL (AF488-HTL) and JF_549i_-HTL^12^ labeled extracellular COL4A2-HaloTag in explants. The fluorogenic ligand JF_585_-HTL^16^ served as the chase label during live pulse-chase imaging. JFX_673_-HTL^14^ and JF_552_-HTL^15^ served as the pulse and chase labels in adult mice. All ligands were synthesized in the Lavis laboratory. Stock solutions (1 mM in DMSO) were stored at −20 °C.

### Adult pulse-chase labeling

Adult *Col4a2-HaloTag* mice received JFX_673_-HTL by retro-orbital injection. To assess pulse coverage after one or two injections, mice were perfused with paraformaldehyde containing JF_552_-HTL to label accessible HaloTag sites that the pulse had left unoccupied. For the turnover measurements, mice received two injections one week apart and were chased for four weeks after the second injection. The chase interval was chosen based on stable-isotope estimates of COL4A2 half-life in mouse brain.^6^ JF_552_-HTL was added during perfusion fixation at the chase endpoint.

Mice of both sexes were 13 weeks old at the first injection. In vivo labeling followed the DELTA method^11^ and published protocols for brain-wide delivery of Janelia Fluor HaloTag ligands.^30^ Each retro-orbital injection delivered 100 nmol JFX_673_-HTL.^31,32^ At the chase endpoint, mice were transcardially perfused at a surgical plane of anesthesia,^33^ maintained through a nose cone, with 50 mL of 4% paraformaldehyde in 0.1 M phosphate buffer containing 20 μL of 1 mM JF_552_-HTL in anhydrous DMSO. Brains were post-fixed overnight in 25 mL of the same fixative containing 5 μL of 1 mM JF_552_-HTL, washed twice for 15 min in PBS, and then washed in PBS for two further nights.

Other organs were post-fixed overnight at 4 °C in 4% paraformaldehyde and washed in PBS in the same way. Brains were bisected at the midline, and tissues were sectioned on a vibratome and mounted on slides: one hemibrain at 100 μm from the midline outwards, and kidney, salivary gland, lung and pancreas at 50 μm, with kidney in cross section spanning cortex and medulla, lung through the left lobe containing bronchioles, salivary gland in a sagittal plane containing the sublingual and submandibular glands, and pancreas in cross section through its lateral aspect. About ten sections were collected through the middle of each of these organs. All sections were stained with DAPI for 2 h and coverslipped with VECTASHIELD HardSet mounting medium without DAPI.

Four mice were used for pulse-chase measurements. One mouse perfused 2–3 h after the second injection served as the pulse-saturation control, two mice that received JF_552_-HTL alone at perfusion served as chase-only controls, and two wild-type mice provided autofluorescence references.

### Imaging of labeled adult organs

Sections were imaged on a TissueFAXS SL slide scanner (TissueGnostics; software version 7.1.6245.137) with an EC Plan-Neofluar 10×/0.30 air objective (Zeiss) and a monochrome Hamamatsu C15440-20UP sCMOS camera, using a Celesta light engine (Lumencor) and a spinning-disk confocal unit with 60 μm pinholes. Excitation and emission were separated with an 81 HE DAPI/FITC/Rhodamine/Cy5 multiband filter set (Zeiss). DAPI, JF552 (CY3) and JFX673 (CY5) were acquired sequentially with exposure times of 150, 70 and 200 ms, respectively, as single planes at 0.672 μm per pixel in 16 bit, with no z-stack and no extended-focus projection. Each tissue region was covered by a mosaic of fields with 9% overlap, and approximately five regions were imaged per slide. For Fig. S2B, salivary gland and kidney sections from a mouse given a single retro-orbital injection of 100 nmol JFX673-HTL were imaged by widefield epifluorescence on the same slide scanner, with the same objective and camera, and are shown as the CY5 channel alone.

### Tissue clearing and light-sheet imaging

For Fig. S2C, a hemibrain from a mouse labeled with a single injection, as for Fig. S2B, was cleared with iDISCO,^34^ with one day each of methanol dehydration, delipidation and clearing, and refractive-index matching. The cleared hemibrain was transferred to phenylmethylsiloxane silicone oil (PDM-7040) for imaging, which also served as the immersion medium, and equilibrated in the imaging chamber for at least 30 min before acquisition. The hemibrain was imaged on a Luxendo MuVi SPIM light-sheet microscope (Bruker) in the Janelia Light Microscopy Facility at 4.4× magnification on a Hamamatsu ORCA-Flash4.0 V3 sCMOS camera. JFX_673_ was excited at 642 nm (80% laser power) using a 4 μm light sheet with dual-sided illumination. The camera was run in line-scan mode (50 lines) with a 200 ms exposure. Volumes were acquired as 3 × 6 tiles with a 5 μm z-step, using resonant destriping (amplitude 2), and were stitched and fused with the Luxendo acquisition software. Images were exported for display with Imaris 10.1.0 (Oxford Instruments).

### Explant pulse-chase timing and labeling

Live pulse-chase imaging of embryonic submandibular gland explants (Video S1 and similar experiments) was used to estimate collagen IV turnover at bud tips and ducts. Separate batches of glands were fixed after chase intervals of 1.5 to 2 h for bud tips and 12 h for ducts. Intervals near the expected half-life were chosen so that both pulse and chase signals could be measured reliably at the endpoint.

Submandibular gland explants were pulse-labeled with 1 μM AF488-HTL for 30 min in untreated explants and 2 h in explants with BB-94-thickened basement membranes to ensure saturation of accessible HaloTag sites (Fig. S4). Explants were washed at least three times with organ culture medium and transferred to fresh medium for the chase. JF_549i_-HTL (1 μM) was added for the final 30 min of the chase in untreated explants and for the final 2 h in BB-94-treated explants, to limit epithelial labeling. At the end of the chase, the explants were rinsed three times with fresh organ culture medium and fixed in 4% paraformaldehyde for 1 h. Lung and kidney explants were pulse-labeled for 1.5 h and fixed after a 13 h chase.

### Pulse saturation and single-dye controls

To test whether the pulse saturated accessible HaloTag sites (Fig. S4), explants were pulse-labeled with AF488-HTL for 0.5 to 3 h (control explants) or 1 h to more than 12 h (explants cultured with BB-94 for one day), then fixed for at least 1 h at room temperature in 4% paraformaldehyde containing 1 μM JF_549i_-HTL to label sites left unoccupied by the pulse. JF_549i_ fluorescence was measured in line-scan regions of interest (ROIs) along the basement membrane, as described below, and placed between two references from the same experiment: explants labeled with AF488-HTL alone (floor) and explants labeled with JF_549i_-HTL alone (maximum). Saturation was calculated as 100 × (1 − (signal − floor)/(maximum − floor)). Single-dye controls were labeled for 30 min (control explants) or 1 h (BB-94-treated explants).

### Inhibitor treatments

Explants were treated with the broad-spectrum metalloproteinase inhibitor BB-94 (batimastat; 5 μM; Selleck Chemical, 50-136-4464) or the myosin II inhibitor blebbistatin (50 μM; MilliporeSigma, 203391). Inhibitors were dissolved in DMSO, and vehicle controls received the same final concentration of DMSO (0.3% v/v).

For pulse-chase measurements under inhibition (Fig. 3A-C), inhibitors were added approximately 24 h before the AF488-HTL pulse and kept in the medium through the pulse and the chase, and explants were fixed after a 2 h chase. For basement membrane integrity (Fig. 3D-F), explants were treated for approximately 24 h before fixation. To test treatment order (Fig. 3H), explants received DMSO or BB-94 from 0 to 48 h, and blebbistatin was added to both groups at 24 h. For in-gel fluorescence (Fig. 4A-D), explants were treated for approximately 24 h before AF488-HTL labeling. Blebbistatin treatment of lung explants (Fig. S5A) lasted approximately 24 h. Treatments during live imaging are described below.

To follow collagen IV accumulation as a proxy for thickness during metalloproteinase inhibition (Fig. S5B), explants were cultured with BB-94 for 0, 6, 12, 24, 30 or 36 h and then fixed for at least 1 h at room temperature in 4% paraformaldehyde containing 1 μM JF549i-HTL to label extracellular COL4A2-HaloTag.

### Immunofluorescence

Explants were fixed in 4% paraformaldehyde for 1 h at room temperature or overnight at 4 °C, rinsed three times for 5 min in PBS, and permeabilized for 30 min at room temperature in PBS containing 0.2% Triton X-100 (PBSTx). Explants were blocked in 5% donkey serum in PBSTx for 2 h at room temperature or overnight at 4 °C, then incubated for 48 h with antibodies against collagen IV (goat polyclonal; MilliporeSigma, AB769; 1:200) and E-cadherin (rat monoclonal, clone ECCD-2; Thermo Fisher Scientific, 13-1900; 1:500) diluted in 1% donkey serum in PBSTx. Explants were washed four to five times for 15 min in PBSTx, incubated for 48 h with Alexa Fluor 488-conjugated F(ab’)_2_ donkey anti-goat (Jackson ImmunoResearch, 705-546-147) and Rhodamine Red-X-conjugated F(ab’)_2_ donkey anti-rat (Jackson ImmunoResearch, 712-296-153) secondary antibodies at 1:200, washed again in PBSTx, and counterstained with DAPI. For Figs. 1C and S2A, COL4A2-HaloTag was labeled with JF_549i_-HTL (100 nM for about 3 h) during explant culture before fixation, and E-cadherin and collagen IV were detected with Alexa Fluor 488- and Alexa Fluor 647-conjugated secondary antibodies, respectively. These explants were mounted in 700 mM N-acetyl cysteine before imaging.^35^

### Imaging of fixed explants

Fixed explants were imaged on a Nikon AX R MP laser-scanning microscope on a Ti2 stand, controlled by NIS-Elements, with a galvano scanner and a 1024 × 1024 frame size. Pulse-chase samples were imaged with a PLAN APO λD 20×/0.80 air objective by two-photon excitation at 980 nm, with AF488 and JF549i emission collected at 500-550 nm and 575-625 nm on non-descanned GaAsP detectors, at 15% laser power and a detector gain of 50. Pulse-saturation samples were imaged with the same objective by one-photon confocal microscopy with sequential 488 nm and 561 nm excitation, and immunostained explants by one-photon confocal microscopy with a Plan Apo λS 40×/1.25 silicone-immersion objective and sequential 488, 561 and 640 nm excitation. Z-stacks were acquired with a step of 2 μm and a pixel size of 0.75-0.86 μm for pulse-chase samples, 5 μm and 0.86 μm for pulse-saturation samples, and 1-2 μm and 0.33-0.43 μm for immunostained explants. Pulse-chase samples and their single-dye controls were imaged with identical settings.

Salivary gland explants of the BB-94 time course (Fig. S5B) were imaged by two-photon excitation at 1040 nm with an Apo LWD 40×/1.15 water-immersion objective, with a z-step of 2 μm and a pixel size of 0.43 μm, and identical settings for all time points.

### Live imaging

Live explants were imaged on the same Nikon AX R MP system by two-photon microscopy, mounted as described above, at 37 °C and 5% CO2 in a stage-top incubator. For live pulse-chase imaging (Video S1), an explant was pulse-labeled with AF488-HTL as described above and imaged every 5 min for 18 h in medium containing 100 nM JF_585_-HTL. The chase intervals used for the endpoint measurements were set from this and similar time series. Background-corrected pulse fluorescence was measured along the basement membrane of each bud or duct on the summed mid-plane and fitted with a single exponential, a·e^(−kt), giving a half-life of ln2/k.

For imaging of breach formation (Video S2 and Fig. 3G), an explant labeled in the same way was imaged by two-photon excitation at 980 nm every 5 min for 8 h 35 min in the presence of blebbistatin, added 4 h before imaging. For imaging of collagen IV puncta (Video S3), explants were pre-treated with DMSO or blebbistatin for approximately 24 h, extracellular COL4A2-HaloTag was labeled with 1 μM JF549i-HTL for 20 min, and the explants were imaged every 2.5 min for approximately 2 h.

Video S1 was denoised with 3D-RCAN.^36^ Because 3D-RCAN normalizes each image stack to its full intensity range, each time point of the denoised series was then rescaled to match the intensity time series of the raw data. Video S2 was denoised with Denoise.ai (NIS-Elements). No bleach correction or registration was applied, and display ranges were adjusted linearly. Each video shows a single optical section. Pixel sizes were 1.38 μm (Video S1), 0.575 μm (Video S2), and 0.432 μm (Video S3).

### Fractional turnover rate from endpoint images

Turnover rates were estimated from pulse and chase fluorescence at a single endpoint per sample. The pulse-labeled fraction was calculated from the corrected pulse and chase signals *P* and *C*, with a calibration factor γ to express the chase signal on the pulse-channel intensity scale.

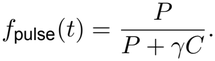

Assuming the total accessible collagen IV pool remained approximately constant, the endpoint pulse fraction divided by the initial pulse fraction *f*_pulse_(0) estimates retention of the original pulse label. We modeled this retention as mono-exponential and calculated the rate constant *k* for a chase interval *t*.

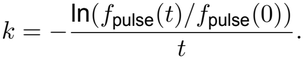

Fractional turnover rates were reported as 100*k* in %/h for embryonic organs and %/week for adult organs, with the chase interval expressed in hours or weeks, respectively. *f*_pulse_(0) was measured from a pulse-saturation control for adult organs, and set to 1 for embryonic explants, in which the pulse labeled at least 97.6% of accessible sites (Fig. S4C).

### Adult organ image analysis

Sections were imaged on a TissueFAXS SL slide scanner (TissueGnostics) using a 10× air objective (NA 0.30) and a Hamamatsu C15440-20UP camera. Exposure times were 150 ms for DAPI, 70 ms for JF_552_ (CY3), and 200 ms for JFX_673_ (CY5). Turnover was quantified from full-resolution, 16-bit OME-TIFF images at 0.672 μm per pixel. Calibration used one no-chase pulse-saturation control mouse and two chase-only control mice. The pulse-saturation control received both pulse injections followed by JF_552_-HTL at fixation, and chase-only controls received JF_552_-HTL at fixation. Wild-type images served as autofluorescence references.

For each organ, calibration used nonoverlapping 512 × 512 pixel tiles pooled across eligible sections within each control mouse. Tiles required at least 90% tissue coverage, or at least 70% for control sets with fewer qualifying tiles. Basement membrane (BM) masks were generated by smoothing the predominant label channel with a Gaussian kernel (one-pixel standard deviation), applying a white top-hat filter (five-pixel radius), and using Otsu thresholding within DAPI-positive tissue. BM-specific intensity was the mean inside the BM mask minus the mean in the same tile’s non-BM tissue outside a three-pixel margin around the mask. Calibration tiles required at least 1,000 pixels in each of the BM and non-BM masks. Kidney pulse-saturation tiles were restricted to cortex using an Otsu threshold on non-BM CY3 medians. Chase-only tiles were retained if their BM coverage was at least half the median BM coverage of the retained pulse-saturation tiles.

The tile medians of BM-specific pulse and residual chase intensities in the pulse-saturation control were denoted *A* and *B*, respectively. The corresponding median chase intensity in each chase-only mouse was denoted *D*. For each chase-only mouse with at least ten retained tiles, we calculated γ = *A*/*D* and estimated *f*_pulse_(0) as 1 − *B*/*D* when *B*/*D* exceeded 0.02 and its 2.5th bootstrap percentile was above zero (2,000 resamples). Otherwise, *f*_pulse_(0) was set to 1. The two chase-only mice’s estimates of γ and *f*_pulse_(0) were averaged within each organ. Using γ = A/(D − B) to account for incomplete pulse saturation would change the turnover rates by about 5% or less. Two brain sections with poor pulse saturation were excluded from the control pool.

For each organ, CY3 background was estimated from the pulse-saturation control and CY5 background from one of the two chase-only controls. Within calibration crops from each control section, 64 × 64 pixel blocks with at least 50% non-BM tissue were ranked by their median non-BM intensity. The median of the pooled non-BM pixels from the upper quartile of blocks gave the section background. The median of the section estimates in each channel was subtracted from the endpoint images. For lung and pancreas, we then subtracted 0.0646 and 0.1165 times the background-corrected CY3 signal, respectively, from CY5 to correct for chase-to-pulse bleedthrough. These coefficients were estimated from the mean ratio of BM-specific CY5 to CY3 signal in chase-only control crops. Other adult bleedthrough coefficients were zero.

We calculated pixelwise rates after the four-week chase. Tissue masks were generated by Otsu thresholding the mean DAPI intensity in 16 × 16 pixel blocks. Pixels with missing or clipped data were excluded, as were pixels with total corrected signal *S* = *P* + γ*C* below 3√(σ^2^_5_ + (γσ_3_)^2^), where σ_5_ and σ_3_ were scaled median absolute deviations of CY5 and CY3 background pixels from the single sections selected for each organ’s noise calibration. To mask areas with low JF_552_ labeling, we summed γ*C* and *S* over the eligible pixels in 32 × 32 pixel blocks and smoothed the two sums separately with a Gaussian kernel with a standard deviation of one block. Blocks with at least 20 eligible pixels and a smoothed chase-to-total ratio below 0.15 were flagged. Connected areas smaller than nine blocks were removed, and the remaining mask was expanded by one block.

Within each region, finite pixel rates that passed the image masks were averaged with weights proportional to *S*. Pulse intensities below 3σ_5_ and pulse fractions above *f*_pulse_(0) were flagged for quality control and retained when they gave finite rates, including negative estimates. Regions with low signal coverage or low preliminary turnover rates were flagged for visual review. Six regions were excluded after review (five with weak or absent label and one small tissue fragment), leaving 162 regions across kidney, brain, salivary gland, lung, and pancreas. Liver was excluded because JF_552_ labeling was too weak for reliable quantification. Retained regions were averaged with equal weight within each mouse. Organ values are reported as mean ± SD across four mice. Organ half-lives were calculated as ln(2) divided by the mean rate constant across mice. In the representative kidney turnover map (Fig. 1G), color encodes rates from 10 to 25%/week and opacity increases with *S*.

### Explant image calibration

Matched explants were saturated separately with either the pulse dye or the chase dye and imaged in both channels using the same acquisition settings as for the pulse-chase samples. The pulse-to-chase bleedthrough factor was calculated as the chase-to-pulse signal ratio in pulse-only images. The chase-to-pulse factor was calculated as the pulse-to-chase signal ratio in chase-only images. In glands, the signals used to estimate these factors were measured along bud, cleft, neck and duct boundaries of six control glands per dye, pooled from three imaging sessions. In lung and kidney explants, they were measured along bud and duct boundaries of one control explant per dye for each organ.

Bleedthrough was corrected in both directions before brightness normalization. The chase signal was scaled to the pulse channel using γ = *P*_sat_/*C*_sat_, where *P*_sat_ and *C*_sat_ are the background-corrected signals from the pulse-only and chase-only saturation controls, respectively.

### Tracing epithelial boundaries in submandibular glands

The bud, cleft, neck and duct epithelial boundaries were manually traced with polylines in Fiji, and the XY coordinates were exported. The traces were interpolated with cubic splines to give evenly spaced points at one-pixel intervals. Fluorescence signal density was measured in a six-pixel-wide band extending three pixels to either side of each trace. Local background was estimated from a surrounding band defined using four-pixel offsets, and its mean intensity was subtracted from the signal density in the measurement band.

Each traced segment was treated as one ROI, and ROIs from the same region were averaged within each gland or explant. Bud tips and clefts were measured in glands chased for 1.5 h, and bud necks and ducts in glands chased for 12 h.

Turnover maps were generated with a custom Python script that repeats this calculation at every point along the traced polyline. Pulse and chase signals were integrated in a 6 μm-wide band centered on the trace, a local background measured in a ring 4 μm outside the band was subtracted, and the integrated signals were averaged over a 51-point sliding window along the trace before the bleedthrough and brightness corrections were applied. The fractional turnover rate at each point was then color-coded along the trace on a fixed scale of 0-40%/h. Maps of lung and kidney explants were produced in the same way, with a 25-point window, a 0-15%/h scale and the calibration constants of the corresponding organ. These maps show a single representative explant; the rates plotted in Figures 2 and 3 were computed per explant as described above.

### Quantification of basement membrane breaches

Breaches were scored in explants immunostained for collagen IV (Fig. 3D-F). The basement membrane of each bud was traced as a single polyline in Fiji on the bud’s center plane, following the E-cadherin epithelial edge where collagen IV was absent so that the trace ran through any gap. A collagen IV profile was taken along each trace, a local background measured on either side was subtracted, and stretches where the corrected signal fell below a fixed threshold were called gaps. Gaps of at least 10 μm were scored as breaches. For each gland, the summed breach length across traced buds was expressed as a percentage of the total traced basement membrane length, and the buds with at least one breach as a percentage of the buds traced. Epithelial blisters, defined as clusters of epithelial cells outside the main bud that are separated from it by basement membrane, were not quantified. Tracing was not blinded to treatment, but gaps were detected automatically with identical settings for all conditions.

### Quantification of basement membrane collagen IV intensity

Collagen IV intensity was measured in explants of the BB-94 time course (Fig. S5B). The basement membrane of each bud was traced in Fiji on the bud’s center plane, as for breach scoring, and JF549i intensity profiles were taken along 12 μm cross-sections perpendicular to the trace, spaced every 2 μm. For each profile, the local background was subtracted, and the signal was integrated across the basement membrane peak. Because the basement membrane is thinner than the optical resolution, this integrated intensity reports the amount of collagen IV and not its physical width. Integrated intensities of all cross-sections were averaged per gland (2,360 cross-sections from 72 buds in total) and normalized to the mean of the 0 h glands. Identical settings were used for all time points.

### Sequential washout

Contralateral submandibular glands from the same E13 *Col4a2-HaloTag* embryo were assigned to group A (prior cleavage blocked) and group B (prior cleavage allowed). Explants were incubated with 5 μM BB-94 (batimastat) for 10 h, then pulse-labeled for 2 h with 1 μM JF_549i_-HTL in the continued presence of BB-94. Unbound ligand was removed with four 7.5 min washes in BB-94-containing medium. Glands were then rinsed four times for 7.5 min in their respective treatment media and cultured in those media for 12 h. Group A received blebbistatin (50 μM) plus BB-94 and group B received blebbistatin (50 μM) with DMSO vehicle in place of BB-94. DMSO concentrations were matched between groups.

Both groups were then incubated with BB-94 and blebbistatin for 1 h. Salivary gland buds were imaged at the end of this shared incubation, before blebbistatin washout (0 h). Blebbistatin was removed with three 7.5 min washes in BB-94-containing medium. Both groups were maintained in BB-94 alone for 8 h and imaged again at 4 and 8 h after washout.

Buds were imaged live by two-photon microscopy at 1040 nm with an Apo LWD 40×/1.15 water-immersion objective and a galvano scanner, in 512 × 512 frames with a pixel size of 0.69 μm and a z-step of 2 μm. Explants were mounted on their filters over a silicone spacer in glass-bottom dishes as described above, with the two groups in separate dishes.

Pulse fluorescence was measured in line-scan ROIs along the bud basement membrane that were followed across the three time points. Signal density was calculated as the summed intensity in the ROI band minus the median background multiplied by the band area, divided by the line length. Each ROI was normalized to its 0 h value, ROIs were averaged within each imaging position, and positions were averaged within each gland.

### Sample preparation for in-gel fluorescence and immunoblotting

To label extracellular COL4A2-HaloTag before lysis, intact salivary gland explants were incubated for at least 1 h in DMEM/F-12 containing 1 μM cell-impermeant AF488-HTL in the continued presence of the assigned inhibitor or vehicle, then washed four times for 2 min each in ligand-free medium containing the same inhibitor or vehicle. For the fibroblast reference, cells were isolated as for mouse embryonic fibroblasts, by mincing the tissue, digesting it in 0.25% trypsin at 37 °C with trituration, and washing in HBSS. Cells were lysed in RIPA buffer with protease inhibitors, and the lysate was labeled with 1 μM AF488-HTL for 30 min at room temperature, so that full-length COL4A2-HaloTag could be labeled without prior assembly into extracellular matrix.

Washed glands were transferred to 20 μL of RIPA buffer (Thermo Fisher Scientific, 89900) supplemented with 1× Halt protease inhibitor cocktail (Thermo Fisher Scientific, 78438) and TURBO DNase (Thermo Fisher Scientific, AM2238) at 2 U/mL and homogenized on ice for 30 to 40 s with a disposable pestle. Protease inhibitors were included to limit cleavage after lysis. EDTA was omitted so that TURBO DNase remained active. Lysates were kept on ice for 30 min and cleared by centrifugation at 16,000 × *g* for 10 min at 4 °C. Each lane contained the lysate of two glands. Gland lysates were loaded per gland and were not normalized to protein concentration.

For the fibroblast immunoblot in Fig. 1B, cells from three confluent wells of a 6-well plate were pelleted and lysed in 120 μL of RIPA buffer with 1× Halt protease inhibitor cocktail and TURBO DNase. Lysates were passed six times through a 30-gauge needle, kept on ice for 30 min, and cleared by centrifugation at 16,000 × *g* for 10 min at 4 °C.

All lysates were denatured in 1× NuPAGE LDS sample buffer (Thermo Fisher Scientific, NP0007) containing 125 mM DTT at 96 °C for 5 min.

### SDS-PAGE, in-gel fluorescence, and immunoblotting

Samples were resolved on Tris-glycine gradient gels, either 4-20% (Thermo Fisher Scientific, XP04200BOX; Fig. 4B) or 4-12% (Thermo Fisher Scientific, XP04120BOX; Fig. 1B, Fig. S6A), in 1× Tris-glycine-SDS running buffer (Thermo Fisher Scientific, LC26754) at 200 V for approximately 80 min, alongside a Spectra protein ladder (Thermo Fisher Scientific, 26634). In-gel AF488 fluorescence was imaged immediately after electrophoresis and before transfer on a LI-COR Atlas imager (LI-COR Biosciences) with 488 nm excitation and 530 nm emission at 100 μm resolution, using Image Studio 6.2. For immunoblotting, gels were rinsed in transfer buffer, and proteins were transferred to a PVDF membrane (Thermo Fisher Scientific, 678003).

Proteins were transferred to the PVDF membrane in 5 mM sodium borate with 0.05% SDS and no methanol, at 20 V for 16 h at 4 °C in a wet-tank system (Bio-Rad). Membranes were blocked in Intercept (TBS) blocking buffer (LI-COR Biosciences, 927-60001) and incubated overnight at 4 °C with antibodies against COL4A2 (rat monoclonal, clone H22; Chondrex, 7071; 1:500), which recognizes the C-terminal NC1 domain (epitope DTLKAGLIR), and HaloTag (mouse monoclonal; Promega, G9211; 1:500). Membranes were then incubated with IRDye 800CW goat anti-rat (LI-COR Biosciences, 926-32219) and IRDye 680RD goat anti-mouse (LI-COR Biosciences, 926-68070) secondary antibodies at 1:5000 for 1 h, and imaged on a LI-COR Atlas imager.

For Fig. 4D, the full-length band and the major band just below it were quantified in the in-gel fluorescence image (488 nm excitation, 530 nm emission). Boxes of equal size were placed on the two bands of every lane within a gel, and a background interpolated from the median intensities immediately above and below each box was subtracted. The lower band was expressed as a percentage of the summed signal of the two bands. Each replicate comprised one lane per treatment within a gel; the four replicates were independently prepared lysate sets from three experiments, run on three gels. The full-length band migrated near the 260 kDa marker, and the quantified lower band ran immediately below it.

### Statistics and reproducibility

Statistical analyses were performed in Python 3.13 with SciPy 1.17.1 and statsmodels 0.14.4. For embryonic explants, each data point is one gland or explant, obtained by averaging its ROIs, except in Fig. S4, where each point is one basement membrane region. For Figs. 1H and S1E, each data point is one mouse, and for Fig. 4D, one gel lane. Summary values are means ± SD. Groups were compared by Tukey’s HSD test (Figs. 2C, 2E, 2G, 2I, 3B, 3C, and S5B; for Fig. 3C on log_2_ fold changes, separately for pulse and chase). For the two-group comparisons in Figs. 2E and 2G, this test is equivalent to an unpaired Student’s t-test. Body weights (Fig. S1E) were compared by two-sided unpaired Student’s t-test. For Fig. 4D, each treatment was compared with its matched DMSO lane by two-sided paired t-test with Holm correction. For Fig. S5B, a one-way ANOVA preceded Tukey’s test. No statistical test was applied to Figs. 1H, 3E, 3F, 4H, and S4. Data came from two experiments for Fig. 2C, one for Figs. 2E and 2G, nine for Fig. 2I, three for Fig. 3B, three for Fig. 3C, two for Figs. 3E and 3F, three for Fig. 4D, three for Fig. 4H, and one for Fig. S5B. Apart from the adult organ regions and the liver described above, no samples were excluded. No sample-size calculation was performed; group sizes were set by the embryos or animals available in each experiment. Analyses were not blinded to treatment.

## Supplementary video legends

**Video S1. Live pulse-chase imaging of collagen IV turnover**. An untreated embryonic mouse submandibular gland explant was pulse-labeled with AF488-HTL (green) and imaged by two-photon microscopy during a JF_585_-HTL chase (magenta). This and similar time series were used to estimate collagen IV turnover rates at bud tips and along ducts and to select chase intervals for the fixed-endpoint pulse-chase experiments. This explant serves as the untreated control for Video S2. Images were acquired every 5 min over 18 h. Scale bar, 100 μm.

**Video S2. Basement membrane breaching during blebbistatin treatment**. A blebbistatin-treated embryonic submandibular gland explant was imaged by two-photon microscopy using the same AF488-HTL pulse (green) and JF_585_-HTL chase (magenta) as in Video S1. JF_585_-HTL also labels intracellular COL4A2-HaloTag, revealing the epithelial cells. A group of epithelial cells protrudes through the basement membrane at a bud tip and extends beyond the original bud contour. Images were acquired every 5 min over 8 h 35 min. Scale bar, 50 μm.

**Video S3. Movement of collagen IV puncta along the outer epithelium**. Extracellular COL4A2-HaloTag was labeled with cell-impermeant JF_549i_-HTL before live two-photon imaging of embryonic submandibular gland explants. Labeled collagen IV puncta move in association with outer epithelial cells in the DMSO vehicle control (left). The blebbistatin-treated explant (right) has few such puncta. Two glands were imaged per condition, one in each of two independent sessions. Images were acquired every 2.5 min. Scale bar, 20 μm.

## Supplementary Figures

**Figure S1.**
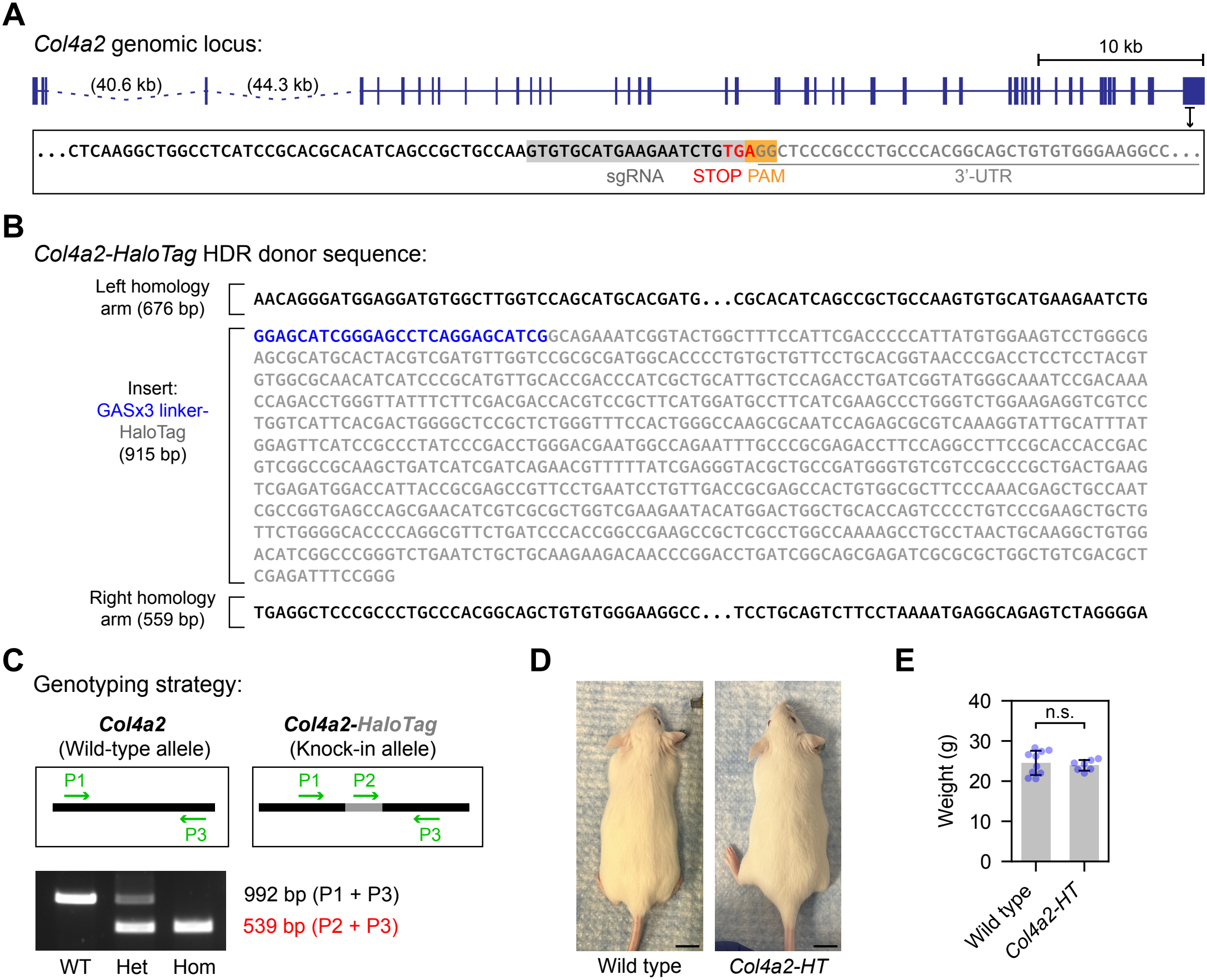
Generation and validation of *Col4a2-HaloTag* knock-in mice. **(A)** Mouse *Col4a2* genomic locus and expanded view around the endogenous stop codon. The single-guide RNA target, protospacer-adjacent motif (PAM), and 3′ untranslated region are indicated. Scale bar, 10 kb. **(B)** Homology-directed repair donor for C-terminal HaloTag insertion. The 915 bp insert encoding a three-repeat Gly-Ala-Ser linker and HaloTag is flanked by 676 bp and 559 bp homology arms. **(C)** PCR genotyping scheme and representative gel for wild-type (WT), heterozygous (Het), and homozygous (Hom) mice. Primer pairs P1/P3 and P2/P3 identify the wild-type (992 bp) and knock-in (539 bp) products, respectively. **(D)** Representative wild-type and homozygous *Col4a2-HT* mice. Scale bars, 1 cm. **(E)** Body weights of wild-type (n = 10) and homozygous *Col4a2-HT* (n = 7) mice. Each dot represents one mouse. Bars show means ± SD. n.s., not significant.

**Figure S2.**
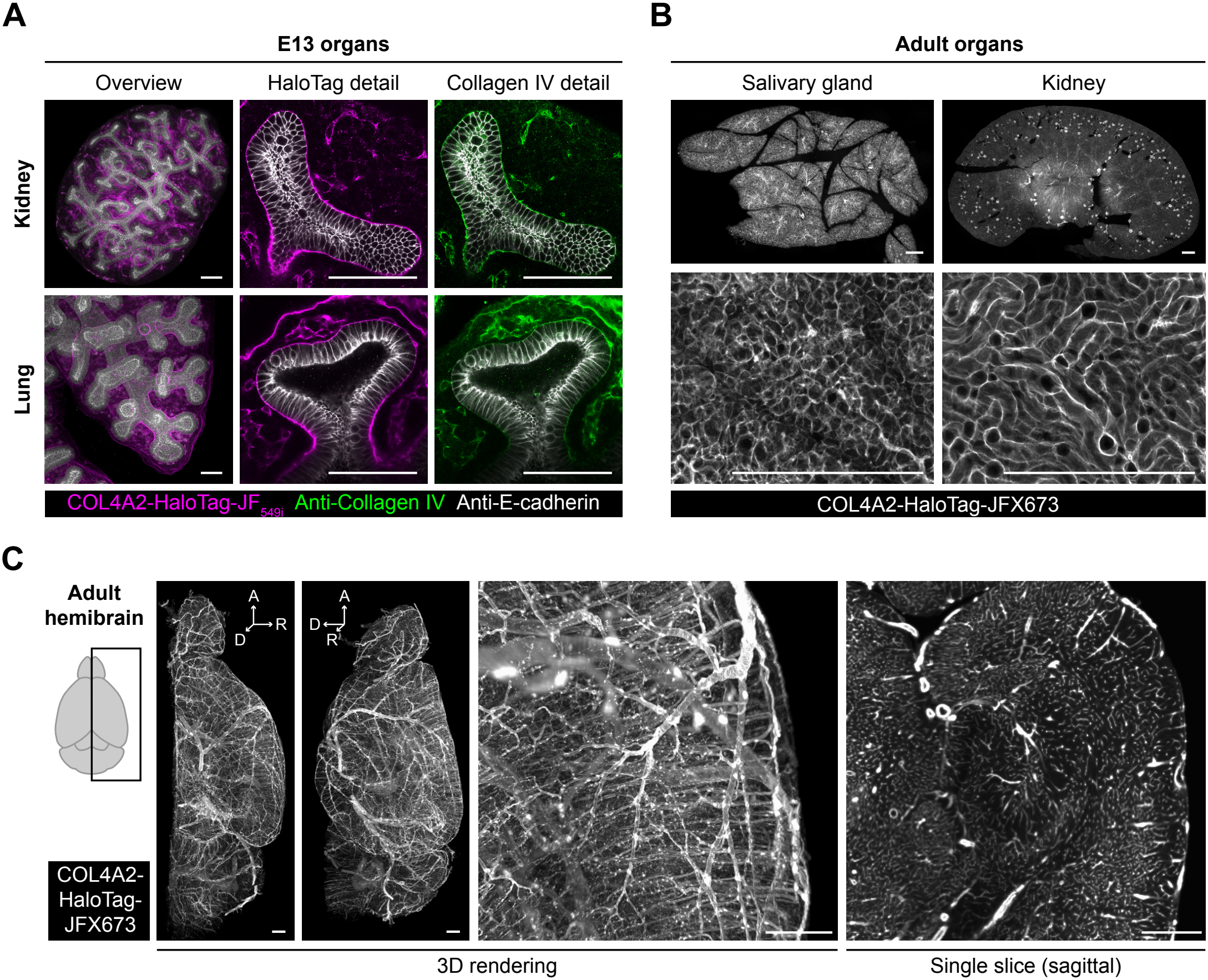
COL4A2-HaloTag labeling in embryonic and adult organs. **(A)** Confocal images of E13 kidney (top) and lung (bottom) from homozygous *Col4a2-HT* mice. The overviews are maximum-intensity projections (left), and the two higher-magnification views show the same optical section for each organ. JF_549i_-HTL was applied during explant culture to label COL4A2-HaloTag (magenta, left and middle). Collagen IV immunostaining is shown in green (right), and E-cadherin immunostaining marks the epithelium in white. **(B)** Epifluorescence images of adult salivary gland and kidney sections from homozygous *Col4a2-HT* mice labeled in vivo by retro-orbital injection of JFX_673_-HTL (grayscale). Overviews (top) are shown above higher-magnification views (bottom). **(C)** Light-sheet images of a cleared adult hemibrain labeled as in B. The schematic marks the imaged region. Three-dimensional renderings are shown alongside a single sagittal slice (far right). Scale bars, 100 μm in A and 500 μm in B and C.

**Figure S3.**
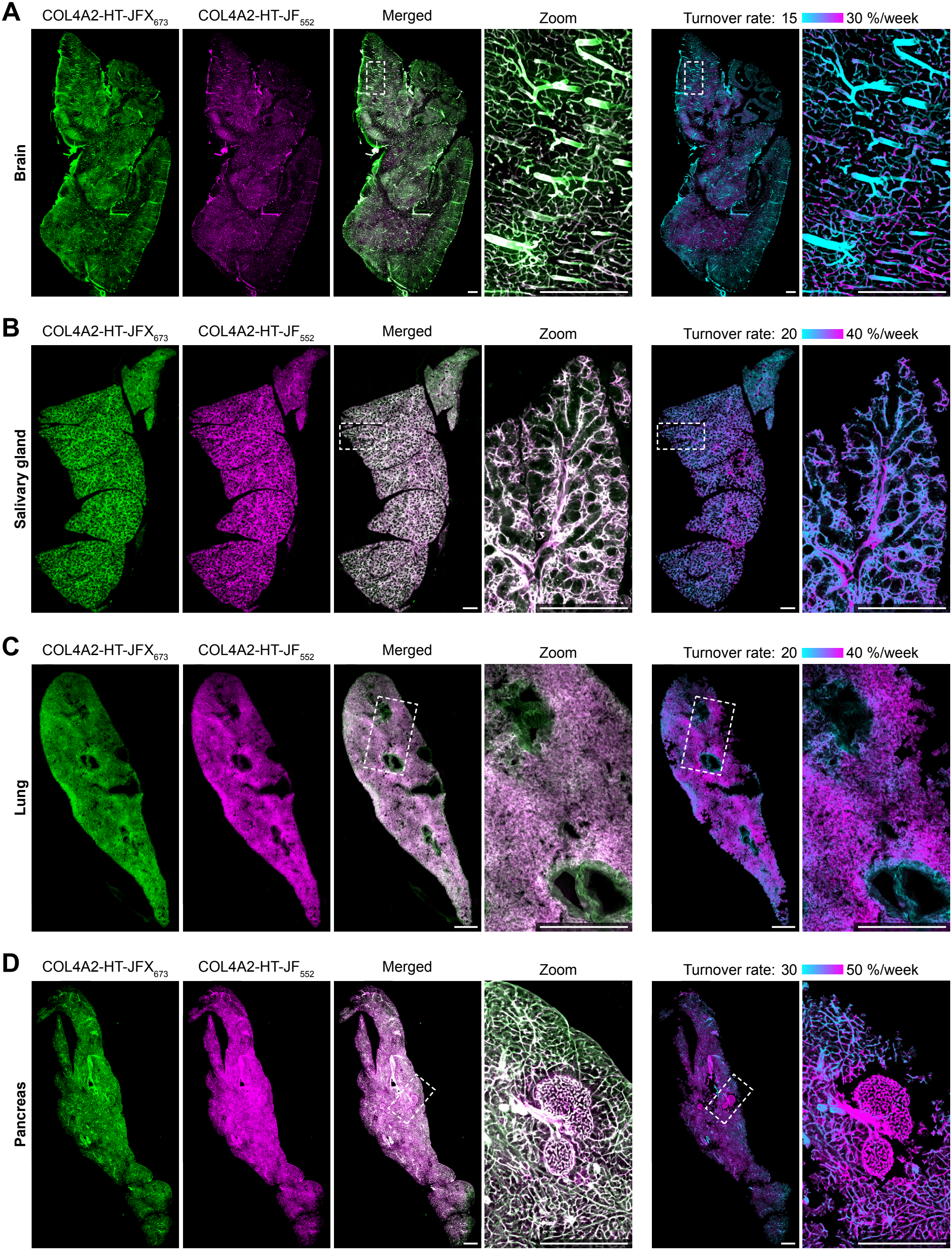
Collagen IV turnover in adult brain, salivary gland, lung, and pancreas. (**A, B, C, D**) Representative adult brain, salivary gland, lung, and pancreas sections, respectively, after a four-week chase as in Fig. 1D. Each row shows JFX_673_-HTL pulse fluorescence (green), JF_552_-HTL chase fluorescence (magenta), a merged image, and a map of apparent fractional collagen IV turnover (%/week). Dashed boxes mark the regions shown enlarged in the merged images and turnover maps. Chase-channel contrast was adjusted for display in the merged pancreas enlargement. Scale bars, 500 μm.

**Figure S4.**
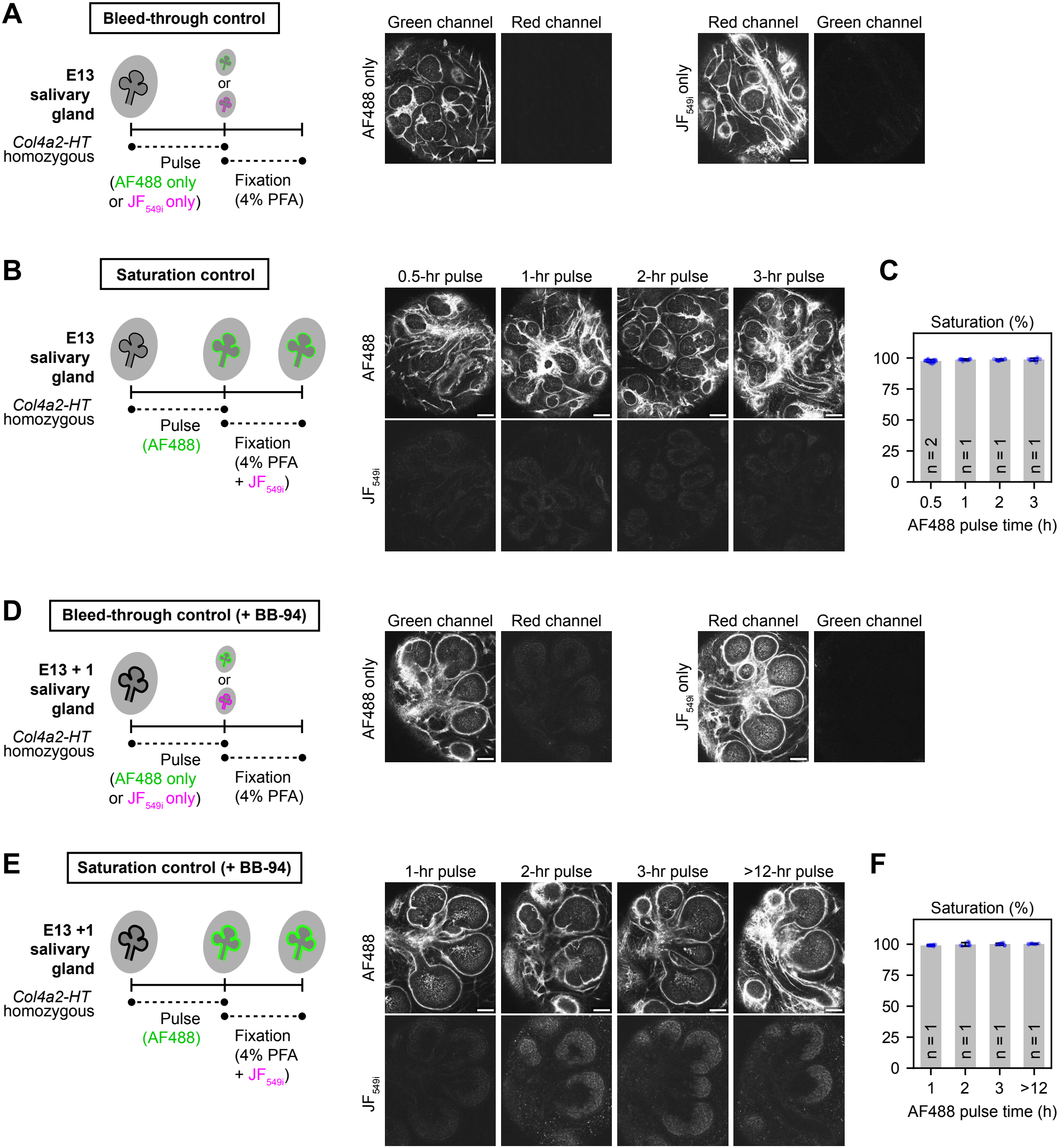
Pulse-label saturation in control and BB-94-treated salivary gland explants. (**A, D**) Single-color bleed-through controls in homozygous *Col4a2-HT* salivary gland explants. Control explants (A) were labeled at E13 for 30 min with either AF488-HTL or JF_549i_-HTL. Explants cultured with BB-94 from E13 to the following day to thicken the basement membrane (D) were labeled for 1 h with either ligand. Both fluorescence channels are shown for each control. (**B, E**) AF488-HTL pulse-duration series in control (B) and BB-94-treated (E) explants. After the indicated pulse, explants were fixed in 4% paraformaldehyde containing JF_549i_-HTL to label accessible HaloTag sites left unoccupied by the pulse. AF488 and JF_549i_ channels are shown in the top and bottom rows, respectively. (**C, F**) Estimated percentage of accessible HaloTag sites occupied by AF488-HTL in control (C) and BB-94-treated (F) explants, based on residual JF_549i_-HTL fluorescence. Each dot represents one sampled basement membrane region, and *n* indicates the number of images. Control data include 10 regions per image, with two images at 0.5 h and one at each longer duration. BB-94 data include 7–10 regions from one image per duration. Bars show means ± SD. Scale bars, 100 μm.

**Figure S5.**
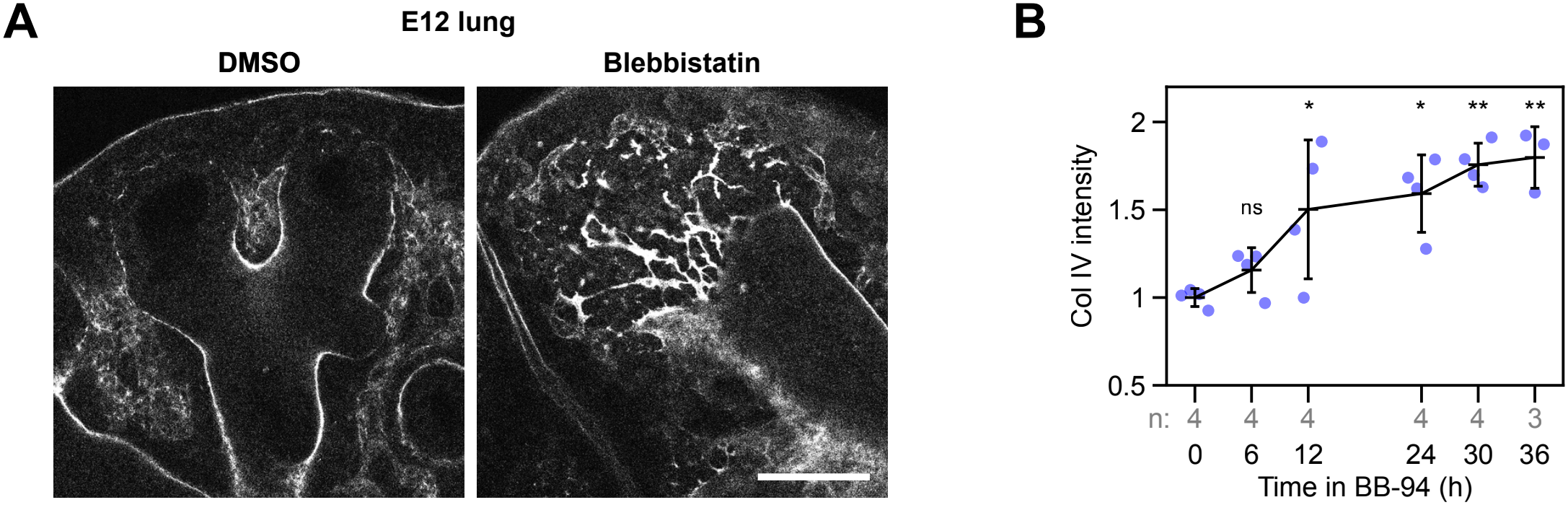
Collagen IV labeling in blebbistatin- and BB-94-treated explants. **(A)** Representative optical sections of E12 lung explants treated with DMSO or blebbistatin. COL4A2-HaloTag was labeled with JF_549i_-HTL. Scale bar, 100 μm. **(B)** Collagen IV intensity at salivary gland bud tips during BB-94 treatment, normalized to 0 h. Each dot represents one gland; the line connects means, and error bars show SD. Tukey’s HSD compared each time point with 0 h. One and two asterisks indicate adjusted p < 0.05 and < 0.01. ns, not significant. This time course informed the 24 h BB-94 pretreatment in Fig. 3H.

**Figure S6.**
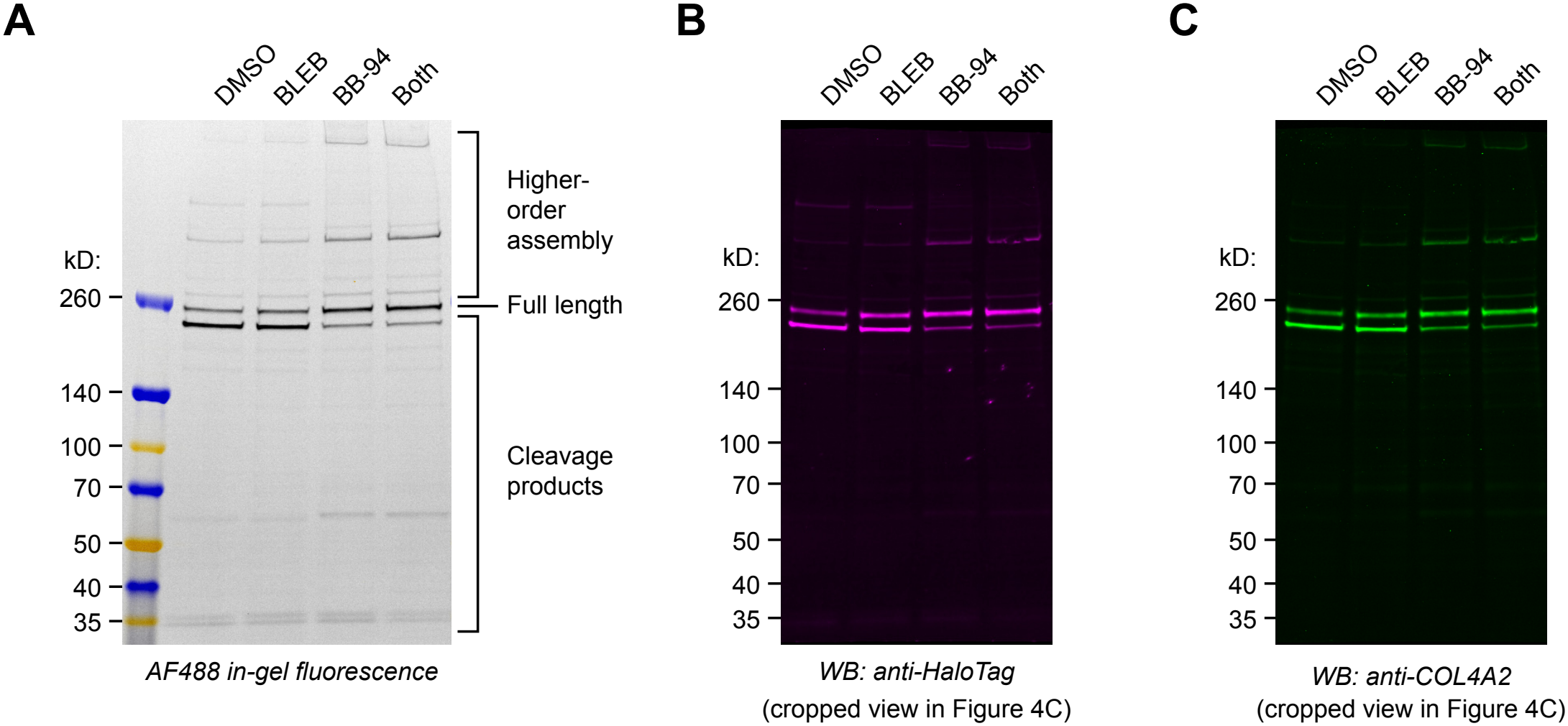
COL4A2-HaloTag in-gel fluorescence and immunoblots. (**A**) AF488 in-gel fluorescence of lysates from salivary gland explants treated with DMSO, blebbistatin (BLEB), BB-94, or both inhibitors. The full-length COL4A2-HaloTag band, higher-molecular-weight species, and putative cleavage products are indicated. (**B, C**) Extended views of the anti-HaloTag (B, magenta) and anti-COL4A2 (C, green) immunoblots shown in Figure 4C. Molecular mass markers are indicated in kDa.

## Notes

### Competing Interest Statement

The authors have declared no competing interest.

## References

1. Yurchenco, P.D. (2011). Basement Membranes: Cell Scaffoldings and Signaling Platforms. Cold Spring Harb Perspect Biol 3, a004911. 10.1101/cshperspect.a004911.

2. Sherwood, D.R. (2021). Basement membrane remodeling guides cell migration and cell morphogenesis during development. Curr Opin Cell Biol 72, 19–27. 10.1016/j.ceb.2021.04.003.

3. Pöschl, E., Schlötzer-Schrehardt, U., Brachvogel, B., Saito, K., Ninomiya, Y., and Mayer, U. (2004). Collagen IV is essential for basement membrane stability but dispensable for initiation of its assembly during early development. Development 131, 1619–1628. 10.1242/dev.01037.

4. Harunaga, J.S., Doyle, A.D., and Yamada, K.M. (2014). Local and global dynamics of the basement membrane during branching morphogenesis require protease activity and actomyosin contractility. Dev Biol 394, 197–205. 10.1016/j.ydbio.2014.08.014.

5. Rebustini, I.T., Myers, C., Lassiter, K.S., Surmak, A., Szabova, L., Holmbeck, K., Pedchenko, V., Hudson, B.G., and Hoffman, M.P. (2009). MT2-MMP-dependent release of collagen IV NC1 domains regulates submandibular gland branching morphogenesis. Dev Cell 17, 482–493. 10.1016/j.devcel.2009.07.016.

6. Fornasiero, E.F., Mandad, S., Wildhagen, H., Alevra, M., Rammner, B., Keihani, S., Opazo, F., Urban, I., Ischebeck, T., Sakib, M.S., et al. (2018). Precisely measured protein lifetimes in the mouse brain reveal differences across tissues and subcellular fractions. Nat Commun 9, 4230. 10.1038/s41467-018-06519-0.

7. Preston, R., Hoyle, A., Stevenson Harris, A., Williams, E., Birtles, T., Chang, J., Swift, J., Eckersley, A., and Lennon, R. (2026). Ageing impacts extracellular matrix turnover and remodelling in the kidney. Matrix Biol Plus 30, 100197. 10.1016/j.mbplus.2026.100197.

8. Wuergezhen, D., Gindroz, E., Morita, R., Hashimoto, K., Abe, T., Kiyonari, H., and Fujiwara, H. (2024). An eGFP-Col4a2 mouse model reveals basement membrane dynamics underlying hair follicle morphogenesis. J Cell Biol 224, e202404003. 10.1083/jcb.202404003.

9. Jones, R.A., Trejo, B., Sil, P., Little, K.A., Pasolli, H.A., Joyce, B., Posfai, E., and Devenport, D. (2023). An mTurq2-Col4a1 mouse model allows for live visualization of mammalian basement membrane development. Journal of Cell Biology 223, e202309074. 10.1083/jcb.202309074.

10. Los, G.V., Encell, L.P., McDougall, M.G., Hartzell, D.D., Karassina, N., Zimprich, C., Wood, M.G., Learish, R., Ohana, R.F., Urh, M., et al. (2008). HaloTag: A Novel Protein Labeling Technology for Cell Imaging and Protein Analysis. ACS Chem. Biol. 3, 373–382. 10.1021/cb800025k.

11. Mohar, B., Michel, G., Wang, Y.-Z., Hernandez, V., Grimm, J.B., Park, J.-Y., Patel, R., Clarke, M., Brown, T.A., Bergmann, C., et al. (2025). DELTA: a method for brain-wide measurement of synaptic protein turnover reveals localized plasticity during learning. Nat Neurosci 28, 1089–1098. 10.1038/s41593-025-01923-4.

12. Kim, D., Park, P., Li, X., Wong-Campos, J.D., Tian, H., Moult, E.M., Grimm, J.B., Lavis, L.D., and Cohen, A.E. (2025). EPSILON: a method for pulse-chase labeling to probe synaptic AMPAR exocytosis during memory formation. Nat Neurosci 28, 1099–1107. 10.1038/s41593-025-01922-5.

13. Jayadev, R., and Sherwood, D.R. (2017). Basement membranes. Current Biology 27, R207–R211. 10.1016/j.cub.2017.02.006.

14. Grimm, J.B., Tkachuk, A.N., Patel, R., Hennigan, S.T., Gutu, A., Dong, P., Gandin, V., Osowski, A.M., Holland, K.L., Liu, Z.J., et al. (2023). Optimized Red-Absorbing Dyes for Imaging and Sensing. J. Am. Chem. Soc. 145, 23000–23013. 10.1021/jacs.3c05273.

15. Zheng, Q., Ayala, A.X., Chung, I., Weigel, A.V., Ranjan, A., Falco, N., Grimm, J.B., Tkachuk, A.N., Wu, C., Lippincott-Schwartz, J., et al. (2019). Rational Design of Fluorogenic and Spontaneously Blinking Labels for Super-Resolution Imaging. ACS Cent. Sci. 5, 1602–1613. 10.1021/acscentsci.9b00676.

16. Grimm, J.B., Muthusamy, A.K., Liang, Y., Brown, T.A., Lemon, W.C., Patel, R., Lu, R., Macklin, J.J., Keller, P.J., Ji, N., et al. (2017). A general method to fine-tune fluorophores for live-cell and in vivo imaging. Nat Methods 14, 987–994. 10.1038/nmeth.4403.

17. Añazco, C., López-Jiménez, A.J., Rafi, M., Vega-Montoto, L., Zhang, M.-Z., Hudson, B.G., and Vanacore, R.M. (2016). Lysyl Oxidase-like-2 Cross-links Collagen IV of Glomerular Basement Membrane. J Biol Chem 291, 25999–26012. 10.1074/jbc.M116.738856.

18. Vanacore, R., Ham, A.-J.L., Voehler, M., Sanders, C.R., Conrads, T.P., Veenstra, T.D., Sharpless, K.B., Dawson, P.E., and Hudson, B.G. (2009). A Sulfilimine Bond Identified in Collagen IV. Science 325, 1230–1234. 10.1126/science.1176811.

19. Bhave, G., Cummings, C.F., Vanacore, R.M., Kumagai-Cresse, C., Ero-Tolliver, I.A., Rafi, M., Kang, J.-S., Pedchenko, V., Fessler, L.I., Fessler, J.H., et al. (2012). Peroxidasin forms sulfilimine chemical bonds using hypohalous acids in tissue genesis. Nat Chem Biol 8, 784–790. 10.1038/nchembio.1038.

20. Moore, K.A., Polte, T., Huang, S., Shi, B., Alsberg, E., Sunday, M.E., and Ingber, D.E. (2005). Control of basement membrane remodeling and epithelial branching morphogenesis in embryonic lung by Rho and cytoskeletal tension. Dev Dyn 232, 268–281. 10.1002/dvdy.20237.

21. Spurlin, J.W., Siedlik, M.J., Nerger, B.A., Pang, M.-F., Jayaraman, S., Zhang, R., and Nelson, C.M. (2019). Mesenchymal proteases and tissue fluidity remodel the extracellular matrix during airway epithelial branching in the embryonic avian lung. Development 146, dev175257. 10.1242/dev.175257.

22. Barrientos, R., Meadowcroft, B., Sánchez-Sánchez, B.J., Stramer, B.M., Paluch, E.K., Charras, G., Banerjee, S., Šarić, A., and Mao, Y. (2026). Basement membrane turnover controls cell shape. Cell. 10.1016/j.cell.2026.07.010.

23. Kyprianou, C., Christodoulou, N., Hamilton, R.S., Nahaboo, W., Boomgaard, D.S., Amadei, G., Migeotte, I., and Zernicka-Goetz, M. (2020). Basement membrane remodelling regulates mouse embryogenesis. Nature 582, 253–258. 10.1038/s41586-020-2264-2.

24. Matsubayashi, Y., Sánchez-Sánchez, B.J., Marcotti, S., Serna-Morales, E., Dragu, A., Díaz-de-la-Loza, M.-C., Vizcay-Barrena, G., Fleck, R.A., and Stramer, B.M. (2020). Rapid Homeostatic Turnover of Embryonic ECM during Tissue Morphogenesis. Developmental Cell 54, 33–42.e9. 10.1016/j.devcel.2020.06.005.

25. Decaris, M.L., Gatmaitan, M., FlorCruz, S., Luo, F., Li, K., Holmes, W.E., Hellerstein, M.K., Turner, S.M., and Emson, C.L. (2014). Proteomic Analysis of Altered Extracellular Matrix Turnover in Bleomycin-induced Pulmonary Fibrosis. Molecular & Cellular Proteomics 13, 1741–1752. 10.1074/mcp.M113.037267.

26. Mao, M., Ishikawa, Y., Labelle-Dumais, C., Wang, X., Kuo, Y.-M., Gaffney, U.B., Smith, M.E., Abdala, C.N., Lebedev, M.D., Paradee, W.J., et al. (2025). A multifunction murine Col4a1 allele reveals potential gene therapy parameters for Gould syndrome. J Cell Biol 224, e202409153. 10.1083/jcb.202409153.

27. Gu, B., Posfai, E., and Rossant, J. (2018). Efficient generation of targeted large insertions by microinjection into two-cell-stage mouse embryos. Nat Biotechnol 36, 632–637. 10.1038/nbt.4166.

28. Sequeira, S.J., Gervais, E.M., Ray, S., and Larsen, M. (2013). Genetic modification and recombination of salivary gland organ cultures. J Vis Exp, e50060. 10.3791/50060.

29. Durkin, M.E., Qian, X., Popescu, N.C., and Lowy, D.R. (2013). Isolation of Mouse Embryo Fibroblasts. Bio Protoc 3, e908. 10.21769/bioprotoc.908.

30. Mohar, B. (2025). Brain-wide delivery of Janelia Fluor HaloTag ligand dyes for tracking protein turnover in mice V.2. protocols.io. 10.17504/protocols.io.kqdg357k1v25/v2.

31. Mohar, B. (2024). Preparation of JF dye for retro-orbital injection in mice V.2. protocols.io. 10.17504/protocols.io.yxmvm7rznv3p/v2.

32. Mohar, B. (2019). Retro-orbital injection of virus or dye in mice. protocols.io. 10.17504/protocols.io.5udg6s6.

33. Mohar, B., and Copeland, M. (2025). Mouse perfusion with JF dye at surgical plane of anesthesia V.1. protocols.io. 10.17504/protocols.io.q26g71ej3gwz/v1.

34. Renier, N., Wu, Z., Simon, D.J., Yang, J., Ariel, P., and Tessier-Lavigne, M. (2014). iDISCO: a simple, rapid method to immunolabel large tissue samples for volume imaging. Cell 159, 896–910. 10.1016/j.cell.2014.10.010.

35. Gut, G., Herrmann, M.D., and Pelkmans, L. (2018). Multiplexed protein maps link subcellular organization to cellular states. Science 361, eaar7042. 10.1126/science.aar7042.

36. Chen, J., Sasaki, H., Lai, H., Su, Y., Liu, J., Wu, Y., Zhovmer, A., Combs, C.A., Rey-Suarez, I., Chang, H.-Y., et al. (2021). Three-dimensional residual channel attention networks denoise and sharpen fluorescence microscopy image volumes. Nat Methods 18, 678–687. 10.1038/s41592-021-01155-x.

